# Integrated single-nucleus atlas reveals sex- and *APOE-ε4*-dependent glial states in Alzheimer’s disease

**DOI:** 10.64898/2026.12.07.772054

**Authors:** Carlota Pereda Serras, Eden Chun, Katherine Espinoza, Ana Almonte-Loya, Umair Khan, Xinyu Tang, Boris Oskotsky, Marina Sirota, Carlo Condello

## Abstract

Sex and *APOE-ε4* are well-established Alzheimer’s disease (AD) risk factors, but it remains unclear how, together, they shape glial states. Microglia and oligodendrocyte precursor cells (OPCs) each make up only 2–5% of cortical nuclei, so individual single-nucleus datasets have too few cells per donor to resolve their subtypes across sex, *APOE* genotype, and disease stage. To address this gap, we integrated three single-nucleus RNA-sequencing datasets from the human dorsolateral prefrontal cortex into an atlas of 4.2 million nuclei from 583 donors and modeled AD stage, sex, and *APOE* genotype in each cell type. AD pathology and sex were each associated with widespread, largely concordant transcriptional changes across all 16 cortical cell types. Within microglia and OPCs, we identified two states for each, whose abundances changed with AD. Both microglial states expanded: the first, a lipid-processing state, resembled disease-associated microglia. The second, a complement-high state, retained homeostatic genes, was already expanded in Intermediate AD, and was more abundant in females regardless of AD stage. In OPCs, AD expanded a state with high expression of OPC identity genes, differentiation brakes, and synaptic genes, consistent with OPCs that do not progress toward myelination. A second OPC state, with weaker expression of OPC identity genes, was depleted in Intermediate AD. Female donors showed the same shift between these two OPC states. *APOE-ε4* did not change the abundance of any glial state but shifted inflammatory and interferon programs, most strongly in microglia. These results suggest that sex influences the abundance of AD-associated glial states, whereas *APOE-ε4* genotype changes their transcriptional programs.

## INTRODUCTION

Most people living with Alzheimer’s disease (AD) are women. Worldwide, dementia prevalence in adults aged 65 and older is higher in women than in men (80 vs 55 per 1,000)^1^. While women live longer, and they only appear more at risk of dementia after age 85, survival does not explain the whole gap^2^. Women with AD also show earlier hippocampal atrophy and more white-matter abnormalities than men, yet less cognitive decline over time^3^. Men with dementia, in turn, have higher mortality than women^4^. Sex also modifies the effects of *APOE-ε4*, the strongest common genetic risk factor for late-onset AD^5^. *APOE* has three common alleles, ε2, ε3, and ε4. Compared with the most common *APOE-ε3/ε3* genotype, each copy of ε4 increases AD risk and lowers the age at onset, whereas ε2 is protective^6–8^. Female *APOE-ε4* carriers have a higher risk of AD than male carriers, and this risk appears at earlier ages^9,10^, with earlier disease onset^10^. Female carriers also have greater loss of brain volume^11,12^, earlier plaque deposition^13^, and more tau deposition^14^. Additionally, women and *APOE-ε4* carriers each become amyloid- and tau-PET-positive at younger ages, with a shorter interval between amyloid and tau positivity^15^. Clinically, female *APOE-ε4* carriers show faster cognitive decline^16,17^. Together, these findings suggest that sex shapes how the brain responds to AD pathology, beyond differences in lifespan.

Many sex effects are concentrated on glial cell types. Across the human cerebral cortex, sex explains more of the expression variance in glia than in other cell types, and glia have the largest per-gene sex effects^18^. In the AD prefrontal cortex, glial cells, and microglia in particular, show more sex differences in disease-associated gene expression than neurons^19^. Microglia are the resident immune cells of the brain: they contribute to neural circuit refinement during development^20^ and clear cellular debris after injury^21^; in AD, they phagocytose Aβ^22,23^ and cluster around and compact amyloid plaques^24,25^, where they can both limit and promote tau pathology^26–33^. Microglia also adopt a disease-associated microglia (DAM) state around plaques, marked by loss of homeostatic genes such as *P2RY12* and *CX3CR1* and induction of *APOE*, *TREM2*, *TYROBP*, *LPL*, and *CST7*^34^. Many AD risk genes identified by genome-wide association studies, including *TREM2, CD33, PLCG2* and *INPP5D*, are expressed mainly by microglia^26,35^, and a recent multi-ancestry GWAS of more than 180,000 AD cases linked several AD risk genes, including *INPP5D, SYK, PICALM* and *PLCG2*, to microglial phagocytosis^36^.

Microglia also differ by sex. In a small human post-mortem study, microglia in female AD brains exhibited more diverse morphologies, whereas microglia in male AD brains were amoeboid and denser^37^. Even without disease, microglia increase with age only in females^38^. In AD, microglia exhibit reduced glutamine and glutamate metabolism, and in females, communication between excitatory neurons and microglia is reduced^39^. MERTK, a receptor that microglia use to engulf apoptotic cells and amyloid plaques^40^, carries female-specific genetic risk in microglia^41^. In mouse models of Aβ pathology, female microglia also progress earlier to an activated state with a greater shift toward glycolysis and less amyloid phagocytosis than male microglia^37,42,43^.

*APOE-ε4* also acts on microglia. *APOE-ε4* microglia show increased inflammatory signaling^44^. Microglia expressing ACSL1, a lipid droplet–associated enzyme, appear only in *APOE-ε4* mouse and human brains^45^. In mice, a distinct microglial subtype emerges in specific cortical areas only in aged *APOE-ε4* 5XFAD mice in response to amyloid plaques, although that study was not sex-balanced^46^. Sex and *APOE-ε4* also interact. Female 5xFAD-*APOE-ε4* mice have less microglial plaque coverage, less *TREM2* in plaque-associated microglia, and higher amyloid burden than males^47^. In tauopathy mouse models, microglia also drive tau pathology, as depleting microglia has been shown to slow the spread of tau^48^. Also, in tauopathy mice, *APOE-ε4* increased brain atrophy and neuroinflammation compared with *APOE-ε3*^49^, and depleting microglia fully prevented this neurodegeneration, although only male mice were studied^50^. Because most of these findings come from mouse models, often of one sex, or from human studies that examined sex and *APOE-ε4* separately, it is not known whether female sex and *APOE-ε4* act together with AD pathology on human microglia.

Oligodendrocyte precursor cells (OPCs) are glial progenitors spread throughout gray and white matter of the adult brain. They persist throughout life and differentiate into myelinating oligodendrocytes, thereby enabling new myelin to form during learning and after injury^51^. OPCs also receive synapses from neurons and have functions beyond myelination^51,52^. The oligodendrocyte lineage is increasingly linked to AD: myelin dysfunction promotes amyloid deposition in mice^53^, *APOE-ε4* impairs myelination through cholesterol dysregulation in oligodendrocytes^54^, and OPCs near amyloid plaques acquire senescence-like features^55^. We focus on OPCs rather than the whole lineage because they are the stage at which cells commit to differentiation, so a failure to generate new oligodendrocytes in AD would originate there.

OPCs also differ by sex. In mice and in culture, male and female OPCs have distinct transcriptomic profiles and cellular characteristics^56^. Female OPCs proliferate and migrate more readily, whereas male OPCs are more prone to differentiate and myelinate^57^. Sex steroids regulate OPC proliferation and maturation differently^58,59^. In AD, oligodendrocyte-lineage cells exhibit sex-biased expression programs and distinct senescence signatures in male and female brains^60,61^. However, it is not well known how OPC states change in the human AD brain, whether AD-associated OPCs fail to differentiate, or how sex and *APOE-ε4* influence them.

Microglia and OPCs are not uniform populations. Single-nucleus RNA sequencing (snRNA-seq) has resolved several microglial states in AD, including disease-associated and lipid-processing states^62–64^. Large cohorts of prefrontal cortex samples from hundreds of donors now exist^65–67^. However, compositional analyses of microglial and OPC subtypes have not accounted for sex and *APOE* genotype in relation to AD pathology. The main limitation is statistical power. In these cohorts^65–67^, microglia and OPCs each make up only about 2–5% of a donor’s cortical nuclei, so each subtype has relatively few nuclei per donor. Each cohort also has few donors in each combination of sex, *APOE* genotype, and disease stage.

Here, we integrated three snRNA-seq cohorts of the human dorsolateral prefrontal cortex (MIT-ROSMAP^65^, Fujita^67^ and SEA-AD^66^) into an atlas of 4.2 million nuclei from 583 donors. The combined atlas provided sufficient power to jointly model AD stage, sex, and *APOE* genotype. It also contained enough microglia (156,208 nuclei) and OPCs (141,435 nuclei) to test subtype composition with three complementary methods: scCODA, a beta mixed-effects GLMM, and Milo. We found that AD pathology and female sex converge on shared stress programs across cortical cell types. Microglia and OPCs each enter distinct AD-associated states, and the microglial expansion is more pronounced in female donors. In OPCs, AD pathology and female sex both shift cells toward a state with strong OPC identity and high expression of differentiation brakes. *APOE-ε4* heterozygosity changes the transcriptional programs of these states rather than their abundance.

## RESULTS

### Integrated 4.2M single-nucleus transcriptomes of human DLPFC brains from 583 donors

To study cell-type-specific responses to AD pathology, sex and *APOE* genotype, we integrated three snRNA-seq cohorts of the human dorsolateral prefrontal cortex (DLPFC): MIT-ROSMAP, Fujita and SEA-AD (Fig. 1a). The combined atlas contained 4,196,373 nuclei from 583 donors: 1.81 million nuclei from 357 MIT-ROSMAP donors, 1.30 million from 367 Fujita donors and 1.08 million from 66 SEA-AD donors. MIT-ROSMAP and Fujita both drew on the ROSMAP cohort, and 207 donors were profiled independently in both datasets, giving 790 donor–dataset samples from 583 unique donors (Fig. 1a, b). Donors covered the full range of AD pathology, with all Braak stages (0 to 6; neurofibrillary tangles)^68^ and CERAD scores (neuritic plaques)^69^ represented. The cohort was 61% female; 59% of donors had no dementia, and *APOE* genotypes were 71% *APOE-ε3/ε3*, 26% *APOE-ε3/ε4*, and 2% *APOE-ε4/ε4* (13 donors) (Fig. 1b).

**Figure 1.**
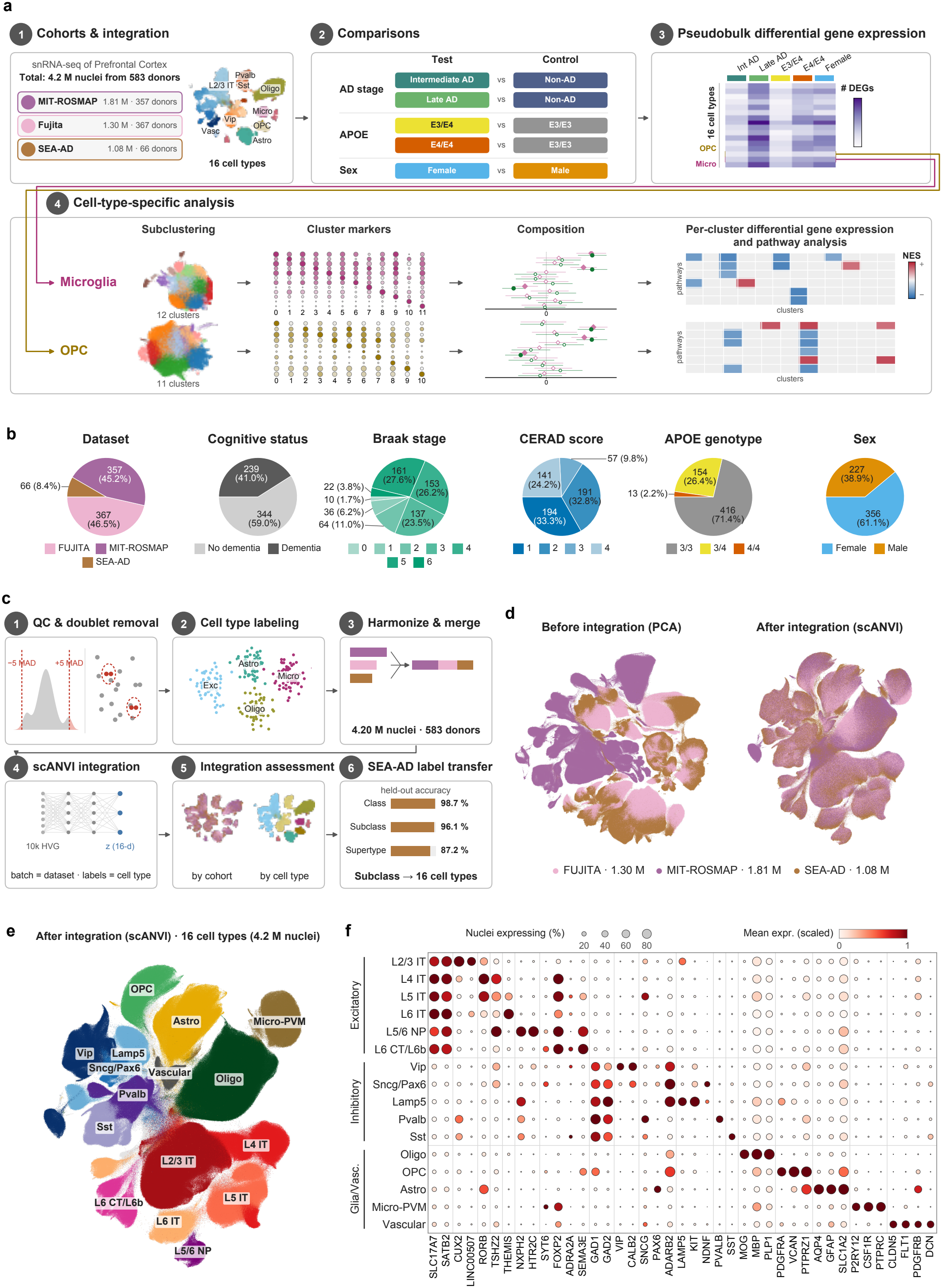
A harmonized snRNA-seq atlas of 4.2 million nuclei from 583 donors across three cohorts. (a) Study overview. Three prefrontal cortex snRNA-seq cohorts (MIT-ROSMAP, Fujita, SEA-AD) were integrated into a single atlas of 16 cell types. Pseudobulk differential expression was tested in every cell type for AD stage (Intermediate AD and Late AD vs Non-AD), *APOE* genotype (E3/E4 and E4/E4 vs E3/E3), and sex (Female vs Male). Microglia (12 clusters) and OPCs (11 clusters) were subclustered for marker, compositional, per-cluster differential expression, and pathway analyses. (b) Donor metadata (n = 583 donors): Dataset, Cognitive Status, Braak stage, CERAD score, *APOE* genotype, and Sex. The cohort pie counts the 790 donor-dataset pairs because 207 ROSMAP donors overlapped between MIT-ROSMAP and Fujita datasets. (c) Atlas-building pipeline: nucleus QC and doublet removal, cell type labeling, harmonization and merging (4.20 M nuclei, 583 donors), scANVI integration (10,000 HVGs; batch = dataset, labels = cell type), integration assessment, and SEA-AD label transfer (held-out accuracy: class 98.7%, subclass 96.1%, supertype 87.2%). Parameters are in Methods. (d) UMAP of all nuclei before (PCA on unintegrated data) and after integration (scANVI latent space), colored by cohort. (e) UMAP of the integrated atlas colored by the 16 cell types. (f) Canonical marker genes (columns) of the 16 cell types (rows, grouped into excitatory neurons, inhibitory neurons, and glial and vascular cells). Dot color, mean log-normalized expression scaled per gene to 0–1 across cell types; dot size, percentage of nuclei expressing the gene.

We built the atlas in six steps (Fig. 1c). First, we removed low-quality nuclei and doublets within each cohort. We then labeled cell types in each cohort with CellTypist, harmonized the metadata, and merged the cohorts. Next, we integrated the three datasets using scANVI with dataset as the batch variable. Finally, we assessed the integration and transferred SEA-AD reference labels, with held-out accuracies of 98.7% for class, 96.1% for subclass, and 87.2% for supertype. Before integration, nuclei separated by cohort, whereas after integration they mixed across cohorts while cell-type structure was preserved (Fig. 1d; overall scIB score^70^ 0.59 to 0.70; Supplementary Fig. 1b, c). The integrated atlas resolved 16 cell types: six excitatory neuron types, five inhibitory neuron types, astrocytes, oligodendrocytes, oligodendrocyte precursor cells (OPCs), microglia/perivascular macrophages (Micro-PVM), and vascular cells (Fig. 1e, f; Supplementary Fig. 1d). Sequencing depth (median UMIs per nucleus) did not differ by AD stage or sex within any cohort (Supplementary Fig. 1a).

### AD pathology and sex are each associated with widespread, largely concordant transcriptional changes across cortical cell types

Before testing differential gene expression, we excluded one donor with a post-mortem interval (PMI) of 85 h, approximately 13 standard deviations above the mean (median PMI 6.1–6.8 h in each cohort). The remaining 582 donors and their nuclei per cell type are summarized in

Supplementary Fig. 2a, b. As AD definitions varied across datasets, AD stages were harmonized using the two neuropathology measures available for all donors across the three datasets: Braak stage and CERAD score. Donor-level quality metrics differed mainly by cohort. They were not associated with AD stage or *APOE* genotype (|ρ| ≤ 0.05) and were only weakly associated with sex (|ρ| ≤ 0.18); all models were adjusted for dataset (Supplementary Fig. 2c). We then tested differential gene expression in each of the 16 cell types by pseudobulk analysis, comparing Intermediate AD and Late AD with Non-AD donors (see Methods), females with males, and *APOE-ε3/ε4* with *APOE-ε3/ε3* carriers.

Late AD, compared with Non-AD, produced the largest transcriptional response. Eleven of the 16 cell types had more than 1,000 differentially expressed genes (DEGs; FDR < 0.05), and excitatory neurons were the most affected (2,213 in L2/3 IT and 2,072 in L5 IT neurons) (Fig. 2a). Intermediate AD changed far fewer genes, with the largest response in Pvalb interneurons (234 DEGs, 135 upregulated). Sex also had a broad effect, with more than 1,000 DEGs in L2/3 IT and L5 IT neurons, Vip interneurons, and astrocytes. In Vip interneurons, astrocytes, and vascular cells, most sex DEGs were lower in females. The number of DEGs in the *APOE-ε3/ε4* comparison was low across cell types, with the most in astrocytes (39 genes). *APOE-ε4/ε4* changed up to 178 genes in L5 IT neurons, but this comparison included only 13 donors (Fig. 2a).

**Figure 2.**
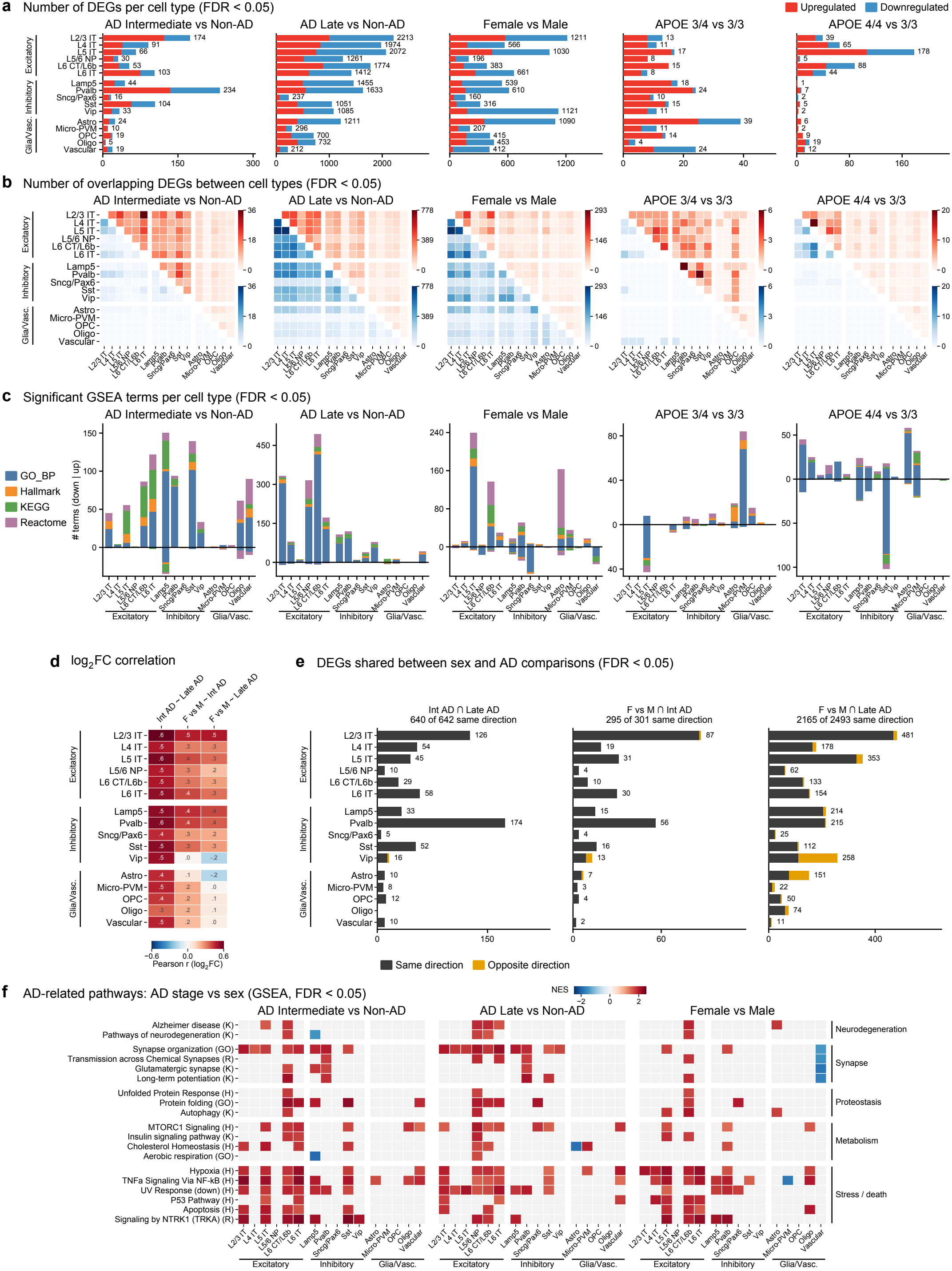
Cell-type-resolved transcriptional responses to sex, AD pathology, and *APOE* genotype across the cortex. (a) Number of pseudobulk DEGs (edgeR, FDR < 0.05) per cell type in each of the five contrasts, split into up-regulated and down-regulated genes. (b) Number of DEGs shared between each pair of cell types in each contrast. The upper triangle shows up-regulated genes, and the lower triangle shows down-regulated genes. (c) Number of significant GSEA terms per cell type (FDR < 0.05; GO Biological Process, Hallmark, KEGG, Reactome). Terms enriched among up-regulated genes are plotted above zero and terms among down-regulated genes below zero. (d) Pearson correlation of logFC per cell type between Intermediate AD and Late AD, between Female vs Male and Intermediate AD, and between Female vs Male and Late AD. (e) DEGs per cell type shared between pairs of the sex and AD contrasts, split into same-direction and opposite-direction genes. (f) GSEA NES of AD-related pathways (FDR < 0.05) in Intermediate AD vs Non-AD, Late AD vs Non-AD, and Female vs Male across cell types, grouped by theme: neurodegeneration, synapse, proteostasis, metabolism, and stress/death. K, KEGG; GO, GO Biological Process; H, Hallmark; R, Reactome.

DEGs were often shared between related cell types. In Late AD vs. Non-AD, up to 778 genes changed in the same direction across pairs of excitatory neuron types (L4 IT and L5 IT, down-regulated genes; 68% of the smaller DEG set), with less overlap between neurons and glia (median 20% of the smaller set, compared with 55% for pairs of excitatory types) (Fig. 2b). To map these gene-level changes onto biological processes, we ran gene set enrichment analysis (GSEA) for each comparison. It showed the same pattern. Late AD had the most enriched pathways, mainly in excitatory neurons. Sex-related pathways were concentrated in L5 IT neurons and astrocytes. Notably, *APOE-ε3/ε4* had the most pathway changes in microglia, despite the small number of DEGs (Fig. 2c).

Intermediate and Late AD changed gene expression in the same direction (r = 0.35 to 0.60 across cell types), and 640 of the 642 DEGs shared between them were concordant (Fig. 2d, e). The sex comparison also largely matched AD effects: 2,165 of the 2,493 DEGs shared between the Female vs Male and Late AD contrasts changed in the same direction (Fig. 2e). At the pathway level, AD and female sex converged on stress and cell-death pathways (hypoxia, TNF-α/NF-κB signaling, p53 and apoptosis) and on mTORC1 signaling in neurons, whereas synapse pathways were enriched in Late AD (Fig. 2f).

These effects were reproduced when each cohort was analyzed separately: per-gene log2FC from the pooled model correlated with those from each cohort fitted alone (r = 0.20 to 0.85 across cell types and contrasts; Supplementary Fig. 2d). The *APOE-ε3/ε4* model included AD stage as a covariate, so its effects were not positively correlated with Late AD effects (r = −0.17 to −0.50). They did, however, correlate with sex effects in Vip interneurons, astrocytes, and vascular cells (Supplementary Fig. 2e). AD stage could not be included in the *APOE-ε4/ε4* model because 10 of its 13 donors were Late AD, so *APOE-ε4/ε4* effects partly reflected AD pathology (r = 0.06 to 0.38 with Late AD; Supplementary Fig. 2e).

Together, these analyses show that AD pathology and sex differences in gene expression across cortical cell types converge on shared stress pathways. In contrast, *APOE-ε3/ε4* altered few individual genes but shifted many pathways, most notably in microglia. In the remainder of this study, we focused on microglia and OPCs, the two least abundant glial cell types (4.3% and 3.4% of nuclei, respectively). Their subtypes have few nuclei per donor in any single cohort and therefore benefit most from the integrated atlas.

### Microglial gene expression differs most in Late AD, partly overlaps with sex, and differs by *APOE-ε3/ε4* at the pathway level

To study microglial responses to AD pathology, we built donor-level pseudobulks from the integrated microglia hub (156,208 nuclei, 578 donors) across the MIT-ROSMAP, SEA-AD and Fujita cohorts (Fig. 3a; Supplementary Fig. 3a). The cohort was balanced across AD stages (39% Non-AD, 30% Intermediate AD, 31% Late AD) and included 61% female donors, 26% *APOE-ε3/ε4* carriers and 13 *APOE-ε4/ε4* donors. We then tested differential gene expression for AD pathology stage, sex, and *APOE* genotype.

**Figure 3.**
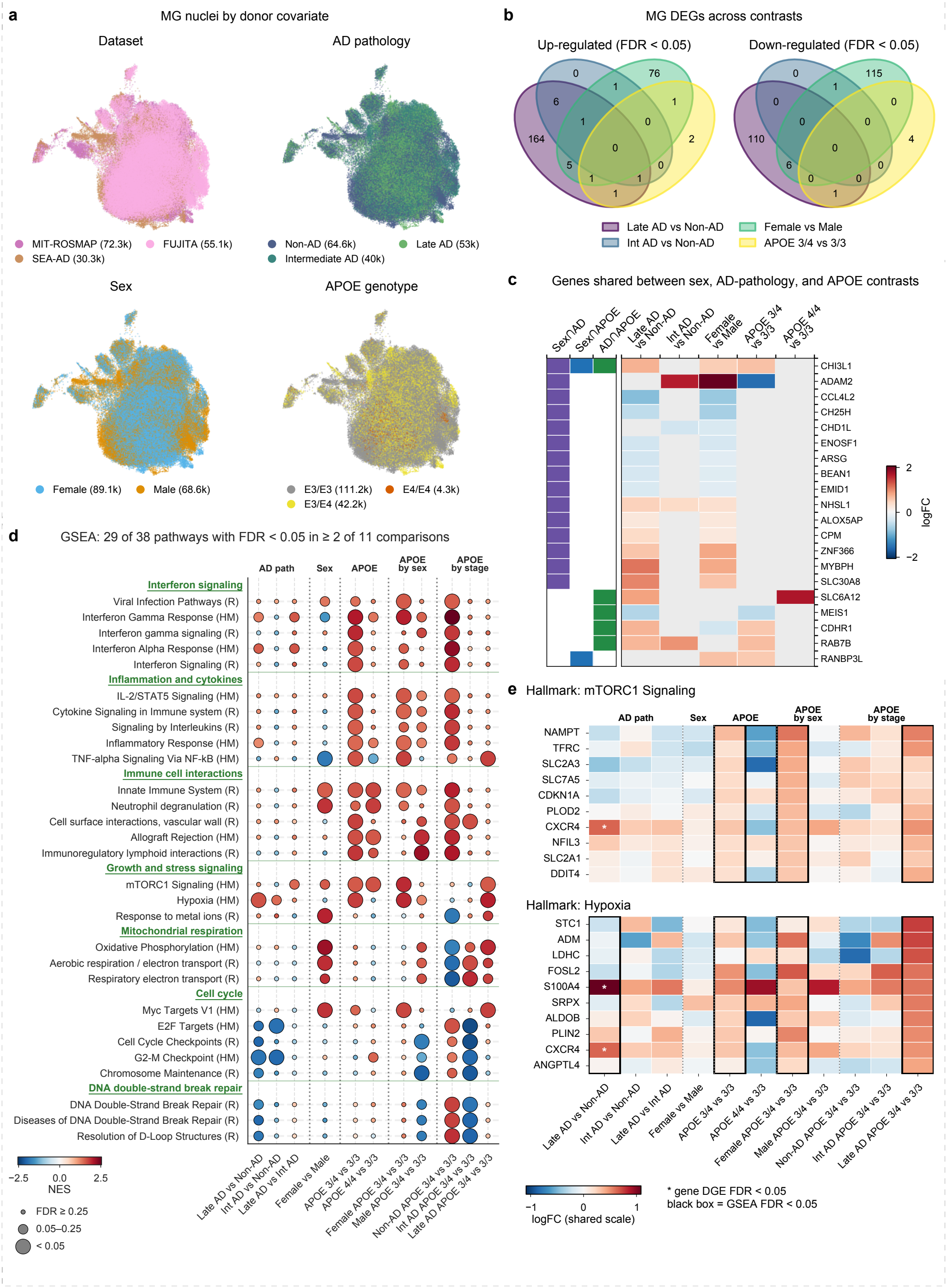
Microglial transcriptional responses to AD pathology, sex, and *APOE* genotype. (a) UMAP of the integrated microglia hub (157,664 nuclei, 578 donors) colored by dataset, AD pathology stage, sex, and *APOE* genotype; nucleus counts per group are given in the legends. (b) Overlap of pseudobulk DEGs (edgeR, FDR < 0.05) among the four main contrasts, split into up-regulated (left) and down-regulated (right) genes. Sex-chromosome genes were excluded from the Female vs Male contrast. (c) logFC of the 20 genes significant in the same direction in at least two of the sex, AD pathology, and *APOE* contrasts. Left annotation, overlap group (Sex ∩ AD, Sex ∩ *APOE*, AD ∩ *APOE*); gray, not significant in that contrast. (d) GSEA (Hallmark, HM; Reactome, R; GO Biological Process, GO) across 11 comparisons, showing 29 of 38 pathways with FDR < 0.05 in at least two comparisons, grouped by theme. Dot color, NES; dot size, FDR. (e) logFC of the ten leading-edge genes of Hallmark mTORC1 Signaling and Hypoxia, taken from the comparison with the lowest GSEA FDR. Asterisks, DGE FDR < 0.05; black boxes, GSEA FDR < 0.05.

Most of the transcriptional changes appeared at the late stage of disease. Compared with Non-AD donors, 295 genes were differentially expressed in Late AD (178 up, 117 down), and fewer than ten in Intermediate AD (Fig. 3b). The comparison between female and male donors yielded the second-largest number of DEGs, whereas the comparison between *APOE-ε3/ε4* vs *APOE-ε3/ε3* yielded very few genes (Fig. 3b). Most DEGs were specific to a single comparison, with pooled Late AD giving the largest unique set (Supplementary Fig. 3b). Sex DEGs overlapped more with AD than with APOE. Of the 20 genes shared between contrasts, 15 were shared between sex and AD, including CHI3L1, MYBPH, SLC30A8 and ZNF366 (Fig. 3c). Several of these genes mark known microglial states^64^. The disease-associated microglia (DAM) genes CHI3L1, NHSL1 and CPM were higher in both Late AD and female donors, whereas the cytokine-response microglia (CRM) genes CCL4L2 and CH25H were lower in both (Fig. 3c). Within AD stages, sex differences were largest in Non-AD and Intermediate AD donors and smaller in Late AD, even though the Late AD and Intermediate AD groups were similar in size (181 and 174 donors). Most sex DEGs kept the same direction in Late AD, and only NR4A3 reversed significantly (Supplementary Fig. 3b, d).

At the pathway level, AD and sex had distinct effects. Cell-cycle and DNA-repair pathways, including E2F targets, G2-M checkpoint, and double-strand break repair, decreased with AD. In contrast, the hypoxia pathway increased (Fig. 3d). Females had higher oxidative phosphorylation, Myc target, metal-ion response, and innate immune pathways, and lower TNF-α/NF-κB signaling than males (Fig. 3d). Although *APOE-ε3/ε4* changed few individual genes, it gave the clearest pathway signal. *APOE-ε3/ε4* carriers had higher interferon, cytokine, and interleukin, innate immune, TNF-α/NF-κB, and mTORC1 pathways (Fig. 3d). These effects depended on sex and disease stage. Interferon, cytokine, and innate immune pathways were strongest in female and Non-AD carriers, whereas TNF-α/NF-κB, mTORC1, and hypoxia were strongest in Late AD carriers (Fig. 3d). The leading-edge genes of the mTORC1 and hypoxia pathways increased together in female and Late AD carriers. Only CXCR4 and S100A4 reached gene-level significance, both in Late AD vs Non-AD (Fig. 3e). At the gene level, APOE effects within strata were small, with most stratum DEGs found in males, and these were not significant in the pooled comparison (Supplementary Fig. 3c).

### Two microglial subpopulations are expanded in association with AD pathology, predominantly in females

We next asked whether AD pathology changes the composition of the microglial population. We performed Leiden clustering at six settings (two neighborhood sizes and three resolutions), tested composition across these settings, and report the setting at which the cluster-level results were reproduced in each dataset, so that no single cohort drove them. This gave 12 clusters, all present in each cohort (Fig. 4a; Supplementary Fig. 4a). Quality metrics did not differ systematically between clusters; the only outliers were cluster 10, with a higher mitochondrial fraction, and clusters 8 and 11, with higher counts (Supplementary Fig. 4b). We then tested whether cluster proportions differed by AD stage, sex, and *APOE* genotype with two complementary methods. scCODA models all clusters jointly as a composition relative to a reference cluster, whereas the beta mixed-effects GLMM tests each cluster separately with a donor-level random effect and is more conservative. Both were corrected for multiple testing across clustering settings.

**Figure 4.**
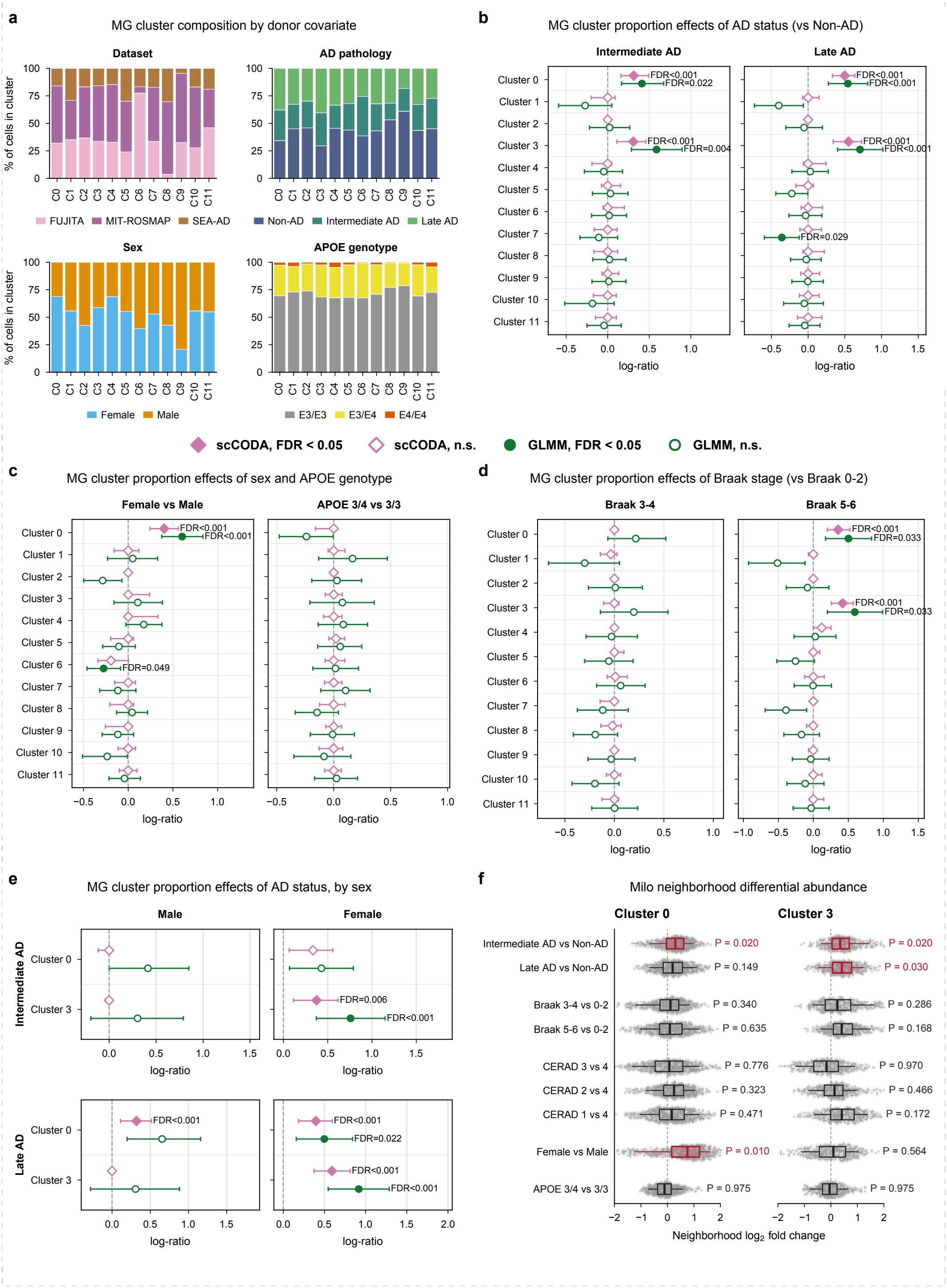
Compositional shifts of microglial subpopulations with AD neuropathology, sex, and *APOE* genotype. (a) Composition (% of nuclei) of the 12 Leiden clusters (Supplementary Fig. 4a) by dataset, AD pathology stage, sex, and *APOE* genotype. (b to e) Cluster proportion effects (log-ratio) from scCODA (diamonds, 94% HDI) and a beta mixed-effects GLMM (circles, 95% credible interval), adjusted for dataset, sex, *APOE* genotype, age at death, and post-mortem interval: filled symbols, FDR < 0.05 (value printed); open symbols, not significant. (b) Intermediate AD and Late AD vs Non-AD. (c) Female vs Male and *APOE-ε3/ε4* vs *APOE-ε3/ε3*. (d) Braak 3–4 and Braak 5–6 vs Braak 0–2. (e) AD pathology effects on clusters 0 and 3, estimated separately in male and female donors. (f) Milo neighborhood log2 fold change of cluster 0 and cluster 3 neighborhoods for each contrast. Gray points, neighborhoods; box, interquartile range; P, permutation-based adjusted P of the median; red, adjusted P < 0.05.

Both methods showed that clusters 0 and 3 expanded in AD. Both clusters were already present in Non-AD donors (median 5.1% and 4.6% of a donor’s microglia) and reached 16.5% and 11.8% in Late AD. Both clusters increased in Intermediate AD (scCODA FDR < 0.001; GLMM FDR = 0.022 for cluster 0 and 0.004 for cluster 3) and in Late AD (all FDR < 0.001) (Fig. 4b). They also increased in donors with Braak stage 5–6 compared with 0–2 (Fig. 4d). Cluster 3 also increased in CERAD 1 (definite AD) compared with CERAD 4 donors (GLMM FDR < 0.001; Supplementary Fig. 4f). The Late AD expansion was consistent across cohorts. With scCODA, both clusters increased within each of the three cohorts, whereas the Intermediate AD effect came mainly from Fujita (Supplementary Fig. 4c, d). In contrast, cluster 7, which corresponds to border-associated macrophages, decreased in Late AD with the GLMM only (FDR = 0.029; Fig. 4b, Supplementary Fig. 5c).

Sex also changed microglial cluster proportions. Cluster 0 was higher in females with both methods (FDR < 0.001), and cluster 6 was slightly lower in females with the GLMM only (FDR = 0.049) (Fig. 4c). *APOE-ε3/ε4* did not significantly impact the proportion of any cluster (Fig. 4c). The AD expansion of cluster 3 was more pronounced in female donors. When models were fitted separately by sex, cluster 3 increased in Intermediate and Late AD only in females. Cluster 0 increased in Late AD in both sexes, with both methods in females but with scCODA only in males (Fig. 4e). Consistent with this, a formal Sex × AD interaction for cluster 3 in Intermediate AD was significant with scCODA (FDR = 0.006) but not with the GLMM (FDR = 0.96) (Supplementary Fig. 4e).

To test these results independently of cluster boundaries, we used Milo, which tests differential abundance in small, overlapping neighborhoods of transcriptionally similar nuclei (7,121 neighborhoods, with a median of 184 nuclei each) and can therefore detect shifts that affect only part of a cluster or cross cluster boundaries. To compare Milo with the cluster-level results, we assigned each neighborhood to a cluster when at least 70% of its nuclei belonged to that cluster, and tested whether the neighborhoods of each cluster shifted together more than expected by chance (200 donor-label permutations; see Methods).

Milo confirmed the Intermediate AD increase of both clusters (P = 0.020), the Late AD increase of cluster 3 (P = 0.030), and the female increase of cluster 0 (P = 0.010). Braak and CERAD effects did not reach significance at the neighborhood level. However, the median neighborhood change was positive for both clusters in every Braak comparison and CERAD 1–2 comparison (Fig. 4f). Together, three methods with different assumptions showed that AD pathology expands clusters 0 and 3 and that cluster 0 is enriched in female donors.

### The two AD-expanded microglia states are distinct and are detected in independent datasets

To understand the identity of the two AD-expanded clusters, we compared their gene expression with all other microglia, with cluster 2 shown as a homeostatic reference (Fig. 5a; Supplementary Fig. 5a). All clusters expressed microglial markers, except cluster 7, which expressed border-associated macrophage genes^71,72^, and cluster 10, which had features of peripheral monocytes^71^ (Supplementary Fig. 5c). Both are non-microglial myeloid populations captured within the Micro-PVM class; they were kept in the compositional models but are not interpreted as microglial states.

**Figure 5.**
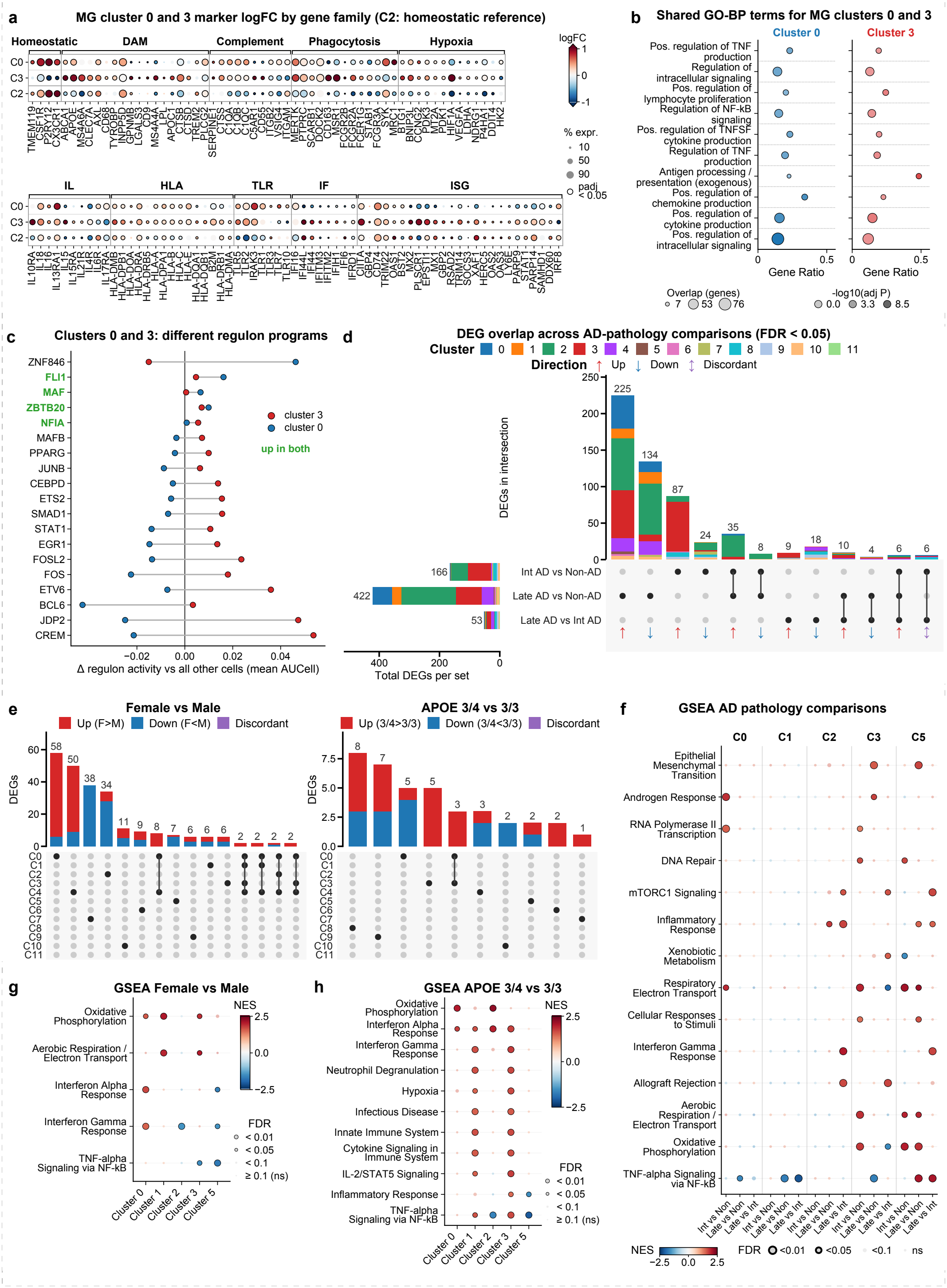
Molecular programs of the AD-expanded microglial clusters 0 and 3 and cluster-resolved responses to AD pathology, sex, and *APOE* genotype. (a) logFC of clusters 0 and 3 vs all other microglia for curated gene families: homeostatic, DAM, complement, phagocytosis, hypoxia, interleukins (IL), HLA, Toll-like receptors (TLR), interferons (IF), and interferon-stimulated genes (ISG). Cluster 2 is shown as a homeostatic reference. Dot size, % of nuclei expressing; black outline, adjusted P < 0.05. (b) GO Biological Process terms enriched (Enrichr) among the up-regulated markers of both clusters 0 and 3. Dot position, gene ratio; size, overlapping genes; shade, −log10 adjusted P. (c) pySCENIC regulon activity (change in mean AUCell score vs all other cells) in clusters 0 and 3. Green, regulons up in both clusters. (d) Overlap of per-cluster pseudobulk DEGs (FDR < 0.05) among the three AD pathology comparisons, stacked by cluster and split by direction (up, down, discordant). (e) Per-cluster DEG overlap for Female vs Male and *APOE-ε3/ε4* vs *APOE-ε3/ε3*; each matrix row is a cluster. (f to h) Per-cluster GSEA: (f) the three AD pathology comparisons in clusters 0, 1, 2, 3, and 5; (g) Female vs Male and (h) *APOE-ε3/ε4* vs *APOE-ε3/ε3* in clusters 0, 1, 2, 3, and 5. Dot color, NES; dot size and outline, FDR.

Cluster 2 had high expression of homeostatic genes (*CX3CR1, P2RY12, P2RY13*)^73^, and lower levels of most DAM, phagocytic, hypoxia and complement genes (Fig. 5a; Supplementary Fig. 5a). In contrast, cluster 3 had low homeostatic gene expression and high levels of DAM and lipid-handling genes (*APOE, GPNMB, LGALS3*, *CD9, LPL, APOC1*), HIF1A, phagocytic receptors (*MSR1, CD163*) and MHC class II genes with their regulator *CIITA* (Fig. 5a). Cluster 0 retained high expression of homeostatic genes (*CSF1R, P2RY12, CX3CR1*) and had higher levels of *TREM2, MRC1, IRAK3, C1QA* and *C1QC* (Fig. 5a; Supplementary Fig. 5a). Because cluster 0 retained homeostatic genes and was already expanded in Intermediate AD, it could represent an early, transitional form of cluster 3, as in the two-step model of DAM activation in mice^34^. Several observations argue against this. *APOE* was three times lower in cluster 0 (logFC 0.31 vs 0.95), and the DAM marker *MS4A4A* and interferon-stimulated genes were lower in cluster 0 but higher in cluster 3 than in other microglia. Both clusters shared TNF, cytokine, and NF-κB programs, with antigen presentation much stronger in cluster 3 (Fig. 5b). We then used pySCENIC to compare regulon activity between the two states, which were largely driven by different transcription factors. Regulons of the AP-1 family (*FOS, FOSL2, JUNB, JDP2*), the *CREB*-family factor *CREM*, and *STAT1* were more active in cluster 3 and less active in cluster 0 than in other microglia (Fig. 5c; Supplementary Fig. 5d).

Both signatures of our AD-expanded clusters, cluster 0 and cluster 3, were detected in independent data. In a multi-ethnic snRNA-seq cohort from Luquez et al.^74^, each signature scored highest in a distinct region of the microglial UMAP (Supplementary Fig. 5e). In a Visium spatial transcriptomics dataset from Miyoshi et al.^75^, the cluster 0 signature was enriched in AD gray matter (NES 1.80, FDR < 0.001), mainly in females, and the cluster 3 signature was enriched in both AD gray and white matter (NES 1.52 and 1.79) (Supplementary Fig. 5f).

### Microglial clusters respond differently to AD pathology, sex, and *APOE* genotype

Within clusters, Late AD had the most DEGs (422 cluster–gene pairs), concentrated in clusters 0, 2, and 3, and most were specific to a single cluster (Fig. 5d, e). Pathway changes were also cluster-specific (Fig. 5f–h). AD increased inflammatory, mTORC1, and oxidative phosphorylation pathways mainly in clusters 2, 3, and 5. Females had lower TNF-α/NF-κB signaling in clusters 3 and 5, matching their lower chemokine expression (Fig. 3c). *APOE-ε3/ε4* increased the interferon-α response across clusters 0 to 3 and innate immune pathways mainly in clusters 1 and 3, reflecting the pooled APOE signal (Fig. 3d). While cluster 5 did not show significant proportion changes (Fig. 4b), it showed changes in gene expression. Cluster 5 expresses cytokine-response and immediate-early genes (*CCL3, CCL4, CCL4L2, NR4A1, FOS, EGR1*), supported by GO terms including cytokine production, response to cytokine, and inflammatory response (Supplementary Fig. 5b and Supplementary Fig. 5d). Importantly, Cluster 5 had more enriched pathways than any other cluster in the AD comparisons. Oxidative phosphorylation and respiratory electron transport were already higher in Intermediate AD, and TNF-α/NF-κB signaling, mTORC1 signaling, interferon-γ response, and inflammatory response rose further from Intermediate to Late AD (Fig. 5f).

### OPC transcriptional responses to AD pathology are distinct from, but partly shared with, sex

To study how OPCs respond to AD pathology, we subset 141,435 nuclei from 578 donors that were assigned to the OPC subclass by label transfer and passed additional contamination filtering (see Methods; no marker-expression cut-off was used) across the MIT-ROSMAP, SEA-AD, and Fujita cohorts and integrated them using scVI (Fig. 6a; Supplementary Fig. 6a). We then performed pseudobulk differential expression analysis for AD pathology stage, sex, and *APOE* genotype.

**Figure 6.**
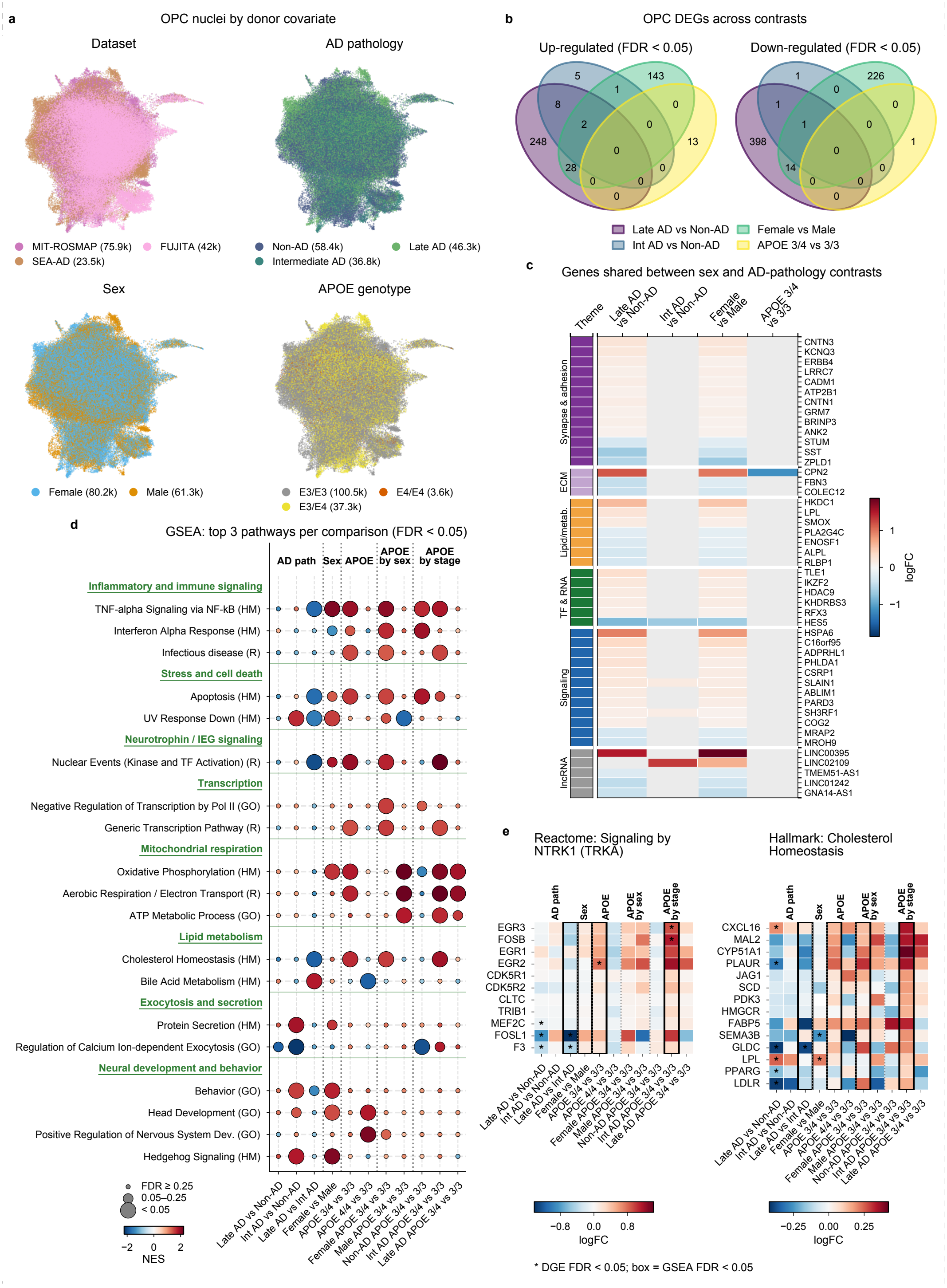
OPC transcriptional responses to AD pathology, sex, and *APOE* genotype. (a) UMAP of the integrated OPC hub (141,435 nuclei, 578 donors) colored by dataset, AD pathology stage, sex, and *APOE* genotype; nucleus counts per group are given in the legends. (b) Overlap of pseudobulk DEGs (edgeR, FDR < 0.05) among the four main contrasts, split into up-regulated (left) and down-regulated (right) genes. Sex-chromosome genes were excluded from the Female vs Male contrast. (c) logFC of the 46 genes significant in the same direction in the Female vs Male contrast and in at least one AD pathology contrast, grouped by functional theme. No gene was shared with the *APOE-ε3/ε4* contrast. Gray, not significant in that contrast. (d) GSEA (Hallmark, HM; Reactome, R; GO Biological Process, GO) across 11 comparisons, showing up to three non-redundant pathways with FDR < 0.05 per comparison (19 pathways; none for Late AD vs Non-AD), grouped by theme. Dot color, NES; dot size, FDR. (e) logFC of leading-edge genes of Reactome Signaling by NTRK1 (TRKA) and Hallmark Cholesterol Homeostasis. Genes are taken from the comparison with the lowest GSEA FDR (boxed): the top ten, plus any other leading-edge gene with DGE FDR < 0.05. Asterisks, DGE FDR < 0.05; black boxes, GSEA FDR < 0.05.

Late AD produced the largest transcriptional response, with 700 DEGs (286 up, 414 down) compared with Non-AD donors (Fig. 6b). Differential gene expression in comparisons of Intermediate AD vs Non-AD and *APOE-ε3/ε4* vs *APOE-ε3/ε3* only yielded 19 and 14 significant genes, respectively. Sex also had a strong effect: 415 genes differed between female and male donors after removing sex-chromosome genes (Fig. 6b).

AD and sex partly acted on the same genes. Forty-six genes changed in the same direction in female donors and in AD; most of them were involved in synapse function, cell adhesion, and signaling, such as *CNTN1*, *CNTN3, KCNQ3, ERBB4 and GRM7* (Fig. 6c). None of these genes were shared with *APOE-ε3/ε4*. Within each AD stage, the sex effect was largest in Non-AD donors: 104 genes differed by sex in Non-AD, 40 in Intermediate AD and 15 in Late AD, and only 11 were significant in more than one stage (Supplementary Fig. 6b, d). Pooled sex DEGs overlapped most with the Non-AD stratum (43 up and 42 down genes; Supplementary Fig. 6b).

Although *APOE-ε3/ε4* changed few individual genes, GSEA showed higher TNF-α/NF-κB, interferon, apoptosis, oxidative phosphorylation and cholesterol homeostasis pathways in *APOE-ε3/ε4* carriers, mostly in females and in Intermediate AD donors (Fig. 6d, Supplementary Fig. 6b, c), but individual genes within key pathways did change in Late AD: In the NTRK1 signaling pathway, FOSL1 and F3 were down-regulated and in the cholesterol homeostasis pathway, *LDLR, PPARG, PLAUR* and *GLDC* were down-regulated and *LPL* and *CXCL16* were up-regulated (Fig. 6e). Cholesterol homeostasis therefore moved in opposite directions: it was enriched among genes up in *APOE-ε3/ε4* carriers but among genes down from Intermediate to Late AD (Fig. 6d, e).

### AD pathology and female sex both shift OPCs from cluster 6 toward cluster 1

We next asked whether AD pathology changes the composition of the OPC population. Leiden clustering identified 11 OPC clusters, present in all three cohorts (Supplementary Fig. 7a, b). Cluster 5 came almost entirely from one donor (88% of its nuclei), and cluster 7 had low sequencing depth (Supplementary Fig. 7c); we did not interpret these clusters further. We tested cluster proportions with two complementary models, scCODA and a beta mixed-effects GLMM. Cluster 1 expanded in Late AD with both methods (scCODA log-ratio 0.68, GLMM 0.87, both FDR < 0.001; Fig. 7a). Cluster 1 was already present in Non-AD donors (median 9.8% of a donor’s OPCs) and reached 16.9% in Intermediate AD and 22.8% in Late AD. It also expanded in Intermediate AD, although only with scCODA (Fig. 7a). The same increase was seen when AD was defined by tau or amyloid pathology alone: cluster 1 expanded in donors with Braak stage 5–6 and with a CERAD score of 1 (definite AD) (Fig. 7c, d). Clusters 3 and 4 also increased in Late AD, but only with scCODA (Fig. 7a). Cluster 6 decreased in Intermediate AD, in CERAD 1 donors, and in females, again only with scCODA (Fig. 7a, b, d). *APOE-ε3/ε4* did not change the proportion of any cluster (Fig. 7b).

**Figure 7.**
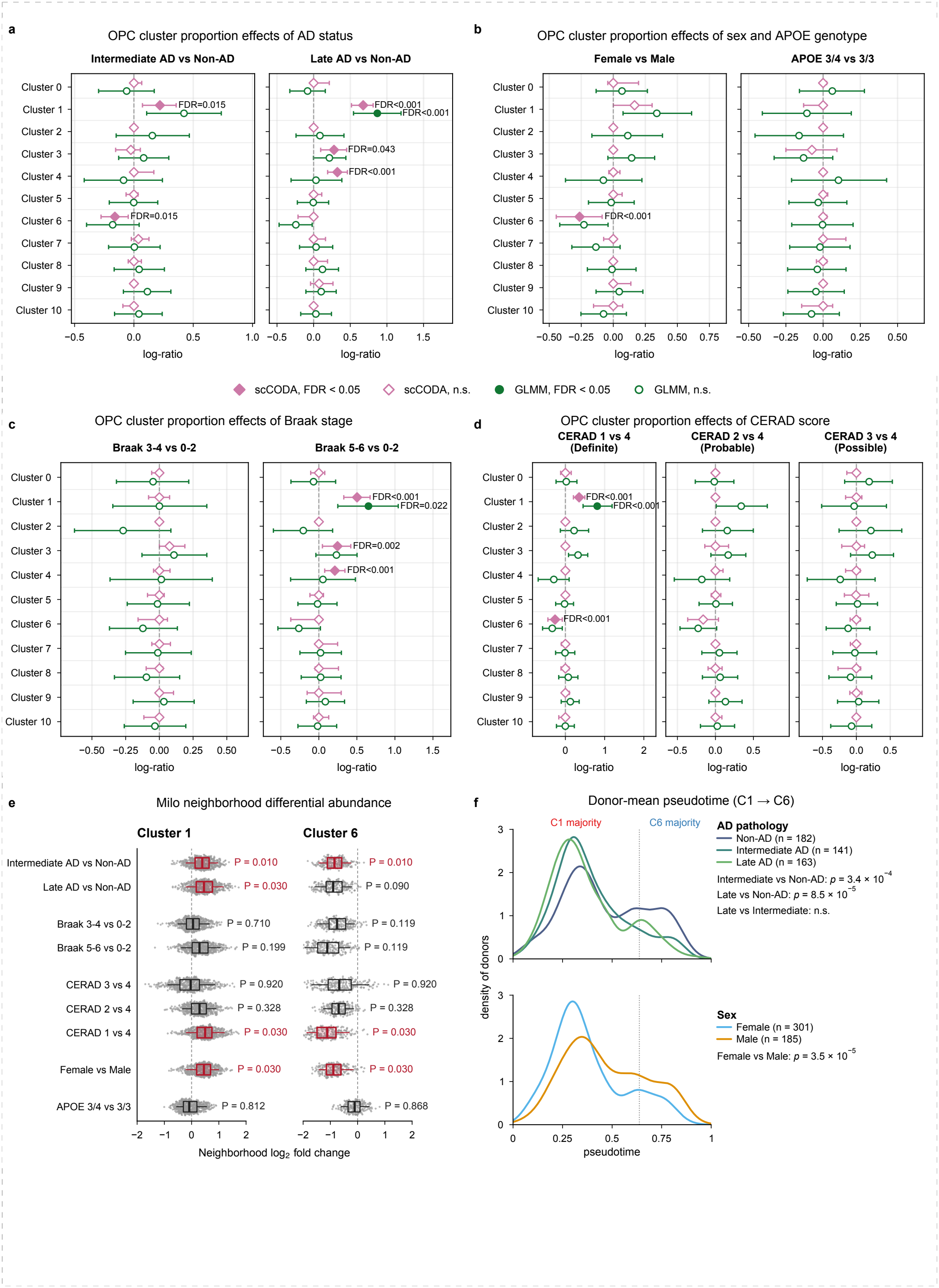
Compositional shifts of OPC subpopulations with AD neuropathology and sex. (a to d) Cluster proportion effects (log-ratio) for the 11 OPC clusters (Supplementary Fig. 7a) from scCODA (diamonds, 94% HDI) and a beta mixed-effects GLMM (circles, 95% credible interval), adjusted for dataset, sex, *APOE* genotype, age at death, and post-mortem interval: filled symbols, FDR < 0.05 (value printed); open symbols, not significant. (a) Intermediate AD and Late AD vs Non-AD. (b) Female vs Male and *APOE-ε3/ε4* vs *APOE-ε3/ε3*. (c) Braak 3–4 and Braak 5–6 vs Braak 0–2. (d) CERAD 1 (definite), 2 (probable), and 3 (possible) vs CERAD 4 (no AD). (e) Milo neighborhood log2 fold change of cluster 1 and cluster 6 neighborhoods for each contrast. Gray points, neighborhoods; box, interquartile range; P, permutation-based adjusted P of the median; red, adjusted P < 0.05. (f) Distribution of donor-mean pseudotime along the cluster 1 → cluster 6 trajectory by AD pathology stage (top) and sex (bottom). P-values are from a linear model of donor means (486 donors with at least 10 nuclei in clusters 1 and 6; adjusted for APOE genotype, sex, age at death, PMI, and dataset). Dotted line: pseudotime at which cluster 6 nuclei become the majority.

To test these results without relying on cluster boundaries, we used Milo, which measures differential abundance in overlapping neighborhoods of nuclei, as described above. Cluster 1 neighborhoods increased in Late AD, Intermediate AD, CERAD 1, and female donors, whereas cluster 6 neighborhoods decreased in Intermediate AD, CERAD 1, and female donors (Fig. 7e).

Because cluster 1 expanded and cluster 6 decreased with AD, we next asked whether AD shifts OPCs from one state toward the other, specifically from cluster 6 to cluster 1. We therefore ordered the 44,162 nuclei of clusters 1 and 6 by pseudotime with Slingshot^76^, which fits a curve through the two clusters and gives each nucleus a position along it, from 0 (cluster 1) to 1 (cluster 6) (see Methods). If AD shifts OPCs toward the cluster 1 state, nuclei from AD donors should sit closer to 0. Indeed, AD donors (both Intermediate and Late AD stages; both P < 0.001) and female donors (P < 0.001) sat closer to the cluster 1 end (Fig. 7f).

We then checked whether the expansion of cluster 1 depended on sex or cohort. When models were fitted separately for each sex, cluster 1 increased in Late AD in both sexes. The effect was supported by both methods in females (FDR < 0.001) but only by the GLMM in males (FDR = 0.033). However, the size of the GLMM effect was similar in both sexes (Supplementary Fig. 7d). When models were fitted within each cohort, the Late AD increase was significant with both methods in MIT-ROSMAP, the largest cohort. In SEA-AD and Fujita, the GLMM estimates were positive but not significant (Supplementary Fig. 7e). Cluster 6 effects did not reach significance in any sex- or cohort-specific model (Supplementary Fig. 7d, f).

### The expanded and depleted OPC subpopulations have distinct transcriptional signatures, with the expanded cluster exhibiting most sex- and *APOE* genotype-associated pathway changes

To understand the identity of clusters 1 and 6, we compared their expression of genes linked to OPC biology^77,78^ with all other OPCs (Fig. 8a; Supplementary Fig. 8a). Cluster 1 kept a clear OPC identity, with higher expression of OPC transcription factors and markers (*SOX5, SOX6, OLIG1, OLIG2, PCDH15, PTPRZ1*) and of the differentiation brakes *LINGO1*^79^ (Fig. 8a; Supplementary Fig. 8a). Myelin and mature-oligodendrocyte genes were not increased, proliferation genes were essentially absent, and genes for cholesterol synthesis and uptake (*HMGCR, HMGCS1, SQLE, LDLR*) were lower. Cluster 6 also expressed OPC markers but had lower levels of *OLIG2, CSPG4, DNER*, and *LINGO1*. Neither cluster resembled committed oligodendrocyte precursors (cluster 9; Supplementary Fig. 8a). The pseudotime axis between clusters 1 and 6 (Fig. 7f) therefore runs from stronger to weaker expression of the core OPC program (for example *SOX5*, *SOX6*, and *OLIG2*), not along differentiation. AD donors sat closer to the cluster 1 end, where OPC identity and differentiation-brake genes were highest. Cluster 1 also expressed genes that connect OPCs to neuronal circuit activity, including glutamate and GABA receptors and synaptic adhesion molecules (*GRIA4, GRIK1, GABRB1, NRXN1, NLGN1*), migration genes, and growth-factor receptors (*ERBB4, NTRK2*) (Fig. 8a). Both clusters were enriched for glutamatergic synaptic transmission (Fig. 8b) but were driven by different transcription factors (Fig. 8c; Supplementary Fig. 8d).

**Figure 8.**
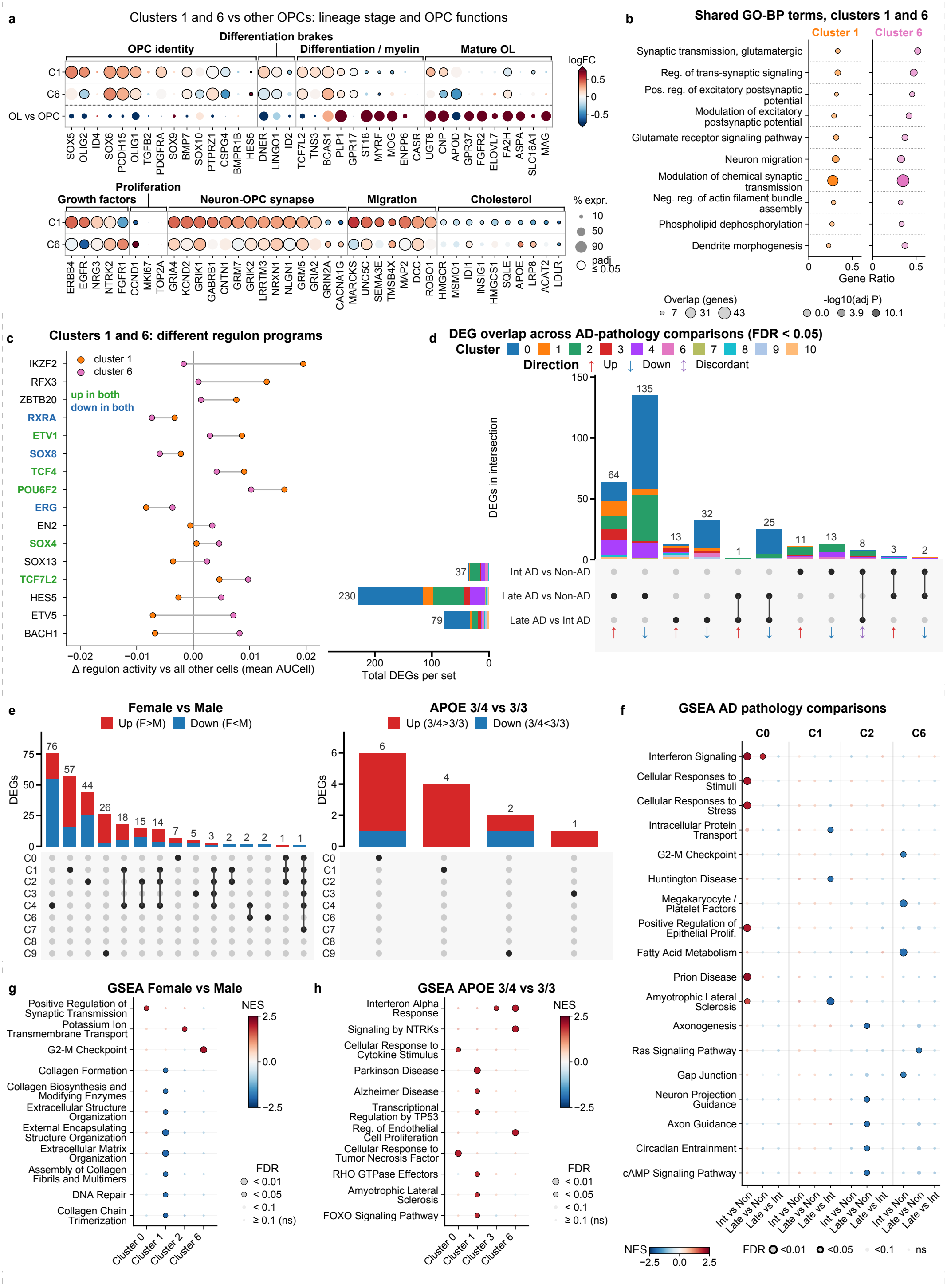
Molecular identity of OPC clusters 1 and 6 and cluster-resolved responses to AD pathology, sex, and *APOE* genotype. (a) logFC of clusters 1 and 6 vs all other OPCs for curated genes of OPC biology. Top: OPC identity, differentiation brakes, differentiation/myelin, and mature-oligodendrocyte genes. Bottom: growth factors, proliferation, neuron–OPC synapse, migration, and cholesterol genes. Bottom reference row, log2FC of atlas oligodendrocytes vs OPCs. Dot size, % expressing; black outline, adjusted P < 0.05. (b) Top 10 of the 51 GO Biological Process terms enriched (Enrichr) among the up-regulated markers of both clusters 1 and 6. Dot position, gene ratio; size, overlapping genes; shade, −log10 adjusted P. (c) The 16 pySCENIC regulons that differ between clusters 1 and 6 (head-to-head FDR < 0.05, |Δ mean AUCell| > 0.003). Each dot is one cluster’s change in mean AUCell score vs all other OPCs. (d) Overlap of per-cluster pseudobulk DEGs (FDR < 0.05) among the three AD pathology comparisons, stacked by cluster and split by direction. (e) Per-cluster DEG overlap for Female vs Male (sex-chromosome genes excluded) and *APOE-ε3/ε4* vs *APOE-ε3/ε3*; each matrix row is a cluster. (f to h) Per-cluster GSEA: (f) the three AD pathology comparisons in clusters 0, 1, 2 and 6; (g) Female vs Male in clusters 0, 1, 2 and 6; (h) *APOE-ε3/ε4* vs *APOE-ε3/ε3* in clusters 0, 1, 3 and 6. Dot color, NES; dot size and outline, FDR.

Within clusters, most Late AD DEGs were down-regulated genes in cluster 0, the immediate-early-gene cluster, and *APOE-ε3/ε4* changed only 13 genes (Fig. 8d, e). Pathway analysis, however, placed many sex- and *APOE*-related changes in cluster 1. In cluster 1, intracellular protein transport and neurodegeneration pathways were lower in Late than in Intermediate AD (Fig. 8f). Collagen, extracellular matrix and DNA repair pathways were lower in females (Fig. 8g). Neurodegeneration, TP53, FOXO and RHO GTPase pathways were higher in *APOE-ε3/ε4* carriers (Fig. 8h). While cluster 4 had the most DEGs between female and male donors (137 autosomal genes; Fig. 8e), none of its sex or *APOE-ε3/ε4* pathways reached significance. Thus, the OPC state that expands with AD is also where many sex- and APOE-related pathway changes occur.

Both cluster 1 and cluster 6 signatures were detected in the independent multi-ethnic snRNA-seq cohort from Luquez et al.^74^, where they scored in distinct regions of the OPC UMAP (Supplementary Fig. 8e). In Visium spatial transcriptomics data from Miyoshi et al.^75^, the cluster 1 signature trended higher in AD in both gray and white matter (NES 1.49 and 1.54; FDR = 0.072 and 0.063), most strongly in the white matter of females (NES 1.68, FDR = 0.052). The cluster 6 signature showed no consistent change (Supplementary Fig. 8f).

## DISCUSSION

In this study, we built a harmonized single-nucleus atlas of 4.2 million nuclei from 583 donors, covering the prefrontal cortex across three cohorts and 16 cell types, and modeled AD stage, sex, and *APOE* genotype together. AD pathology and sex converge on the same stress programs. Microglia and oligodendrocyte precursor cells (OPCs) each show distinct AD-associated states: specific subpopulations of both cell types expand in AD (microglial clusters 0 and 3; OPC cluster 1), while one OPC subpopulation (cluster 6) decreases. Finally, *APOE-ε3/ε4* shifted the transcriptional programs of these cells without a detectable change in their proportions.

Across all 16 cell types, Intermediate and Late AD showed 640 shared, concordant differentially expressed genes (DEGs) (Fig. 2d,e). AD and female sex also shared hypoxia, TNF-α/NF-κB, p53, and mTORC1 pathways (Fig. 2f). Within individual cell types, the shared genes were cell-type specific. In OPCs, they shared 46 synapse and adhesion genes, such as CNTN1, ERBB4, and GRM7 (Fig. 6c). In microglia, disease-associated microglia (DAM) genes were higher and cytokine-response microglia (CRM) genes lower in both Late AD and female donors (Fig. 3c).

The sex effect was largest in Non-AD donors and smallest in Late AD (Supplementary Figs. 3 and 6), which could indicate that pathology reduces baseline sex differences. Because female effects largely matched AD effects (2,165 of 2,493 genes shared between the female and Late AD contrasts changed in the same direction; Fig. 2e), cells in older female brains without AD may already show part of the AD-associated transcriptional response, including the stress and cell-death pathways shared between the two contrasts (Fig. 2f). The two sexes would then converge as male brains undergo these changes with pathology. Alternatively, strong pathology-driven changes may overshadow baseline sex differences. Lower power could also be a contributing factor, since Late AD included only 51 male donors, compared with 98 in the Non-AD group.

In microglia, AD pathology expanded two distinct states. Cluster 3 had a DAM-like profile, with high expression of lipid metabolism and MHC class II genes and low expression of homeostatic genes. In contrast, cluster 0 kept its homeostatic genes and also expressed *TREM2*, complement genes (*C1QA, C1QC*) and *MRC1* (Fig. 5a). Cluster 0 is unlikely to be an early form of cluster 3, as it had lower APOE, lower interferon-stimulated genes and different transcription factors (Fig. 5c). Cluster 3 resembles the AD1 state of Gerrits et al. (2021)^62^ and the lipid-processing, *GPNMB*-high state of Sun et al. (2023)^63^. Cluster 0, on the other hand, was complement-high and already expanded in Intermediate AD, so we hypothesize that it contributes to early pathogenic changes such as aberrant synaptic refinement^80^ and neuronal excitotoxicity^81,82^, consistent with the notion that circuit-level excitatory-inhibitory imbalance may underlie the comorbid seizure activity observed in the early stages of AD^83,84^. In line with this, Intermediate AD already altered synaptic pathways in excitatory and inhibitory neurons, with the largest response in Pvalb interneurons (Fig. 2a,c,f). The Late AD expansion of both states was replicated across all cohorts, and the earlier Intermediate AD expansion was supported by scCODA, the GLMM, and Milo in the pooled data, although these results were mainly driven by the Fujita cohort (Fig. 4b,f; Supplementary Fig. 4c,d).

In sex-stratified models, the increase in cluster 3 was larger in females and significant only in females (Fig. 4e). This aligns with previous reports of a stronger microglial AD response in females^43,85^. However, most reference DAM gene sets are derived from mouse models or other brain regions. In mice, sex chromosomes also shape the glial interferon response to myelin damage through TLR7^86^, but that effect was male-biased, whereas ours is female-biased.

However, a formal Sex × AD interaction was significant with scCODA, but not with the GLMM (Supplementary Fig. 4e). With only 51 males in Late AD, the male estimates were less precise. Spatially, cluster 0 was enriched in AD gray matter in females, and cluster 3 in both gray and white matter (Supplementary Fig. 5f). In Visium, however, the Sex × AD term for the cluster 3 signature was negative in both compartments (Supplementary Fig. 5f). The most robust sex effect was that cluster 0 was higher in females with every method, independent of AD (Fig. 4c,f). Since AD pathology expands the same cluster, female brains may enter AD with more microglia already in an AD-associated state. Sex-balanced mouse models of amyloid-β and/or tau pathology, including models that separate chromosomal from gonadal sex, could test whether this female bias in microglial states affects how pathology progresses.

Additionally, microglial states could be modeled in human cells, for instance, by exposing iPSC-derived microglia to myelin debris, apoptotic neurons, or amyloid-β or tau fibrils, thereby generating states that map onto those of human brain microglia^87^. CRISPRi screens can also be used to modulate transcriptional regulators and shift microglia into disease-relevant activation states^88^. These tools could test how transcription factors active in clusters 0 and 3 affect phagocytosis, aberrant signaling to neurons, or responses to specific pathologies.

In OPCs, AD pathology expanded cluster 1, a state that keeps a clear OPC identity but does not progress toward differentiation. Cluster 1 had strong OPC transcription factor activity and higher DNER and LINGO1, two brakes on differentiation, but no increase in myelin genes and almost no proliferation genes, and lower cholesterol synthesis and uptake (Fig. 8a). Instead, it had higher glutamate and GABA receptor and synaptic adhesion genes, so we propose that it reflects OPCs engaged in circuit remodeling rather than inflammation^52^, consistent with the arrested, non-differentiating OPC described in AD^89^. Whether cluster 1 OPCs also acquire the senescence-like features described in OPCs near amyloid plaques remains to be tested^55^.

LDLR and other cholesterol homeostasis genes were also lower in Late AD at the pooled level (Fig. 6e), suggesting a myelin-lipid deficit. This links our data to cholesterol dysregulation in *APOE-ε4* oligodendrocytes^54^ and to evidence that myelin dysfunction promotes amyloid deposition^53^. In mature oligodendrocytes, Late AD changed few of these genes: among myelin genes, only *MOG* was lower (logFC −0.17, FDR = 0.009), the cholesterol synthesis genes *SQLE* and *DHCR24* were higher (FDR < 0.01), and no myelination or cholesterol gene set was enriched, so a myelin-lipid deficit is not evident at the transcript level in oligodendrocytes. Cholesterol homeostasis was, however, higher in *APOE-ε3/ε4* carriers but lower in Late than in Intermediate AD (Fig. 6d,e), suggesting that genotype and pathology pull cholesterol metabolism in opposite directions. Mouse models that express human *APOE* alleles could separate these effects: For instance, in amyloid-β mouse models, human *APOE-ε4* increases plaque formation compared with *APOE-ε3*^90,91^. In tauopathy mice, APOE4 promotes glial lipid accumulation and disrupts cholesterol metabolism^92^, and in the same model, removing APOE4 from neurons reduces myelin deficits and disease-associated oligodendrocytes^93^. However, these studies used homozygous *APOE-ε4* mice. Therefore, crossing *APOE-ε3/ε3* and *APOE-ε3/ε4* knock-in mice of both sexes with amyloid or tau models, and profiling OPCs at multiple stages of pathology could test whether *APOE-ε4* and pathology act on OPC cholesterol metabolism, and how the effects differ by sex.

The OPC cluster 1 expansion in AD was statistically robust across the three compositional methods and pseudotime, and in the Braak stage or CERAD score comparisons (Fig. 7). Cluster 1 was higher and cluster 6 lower in females, but the Late AD effect on cluster 1 was similar in size in both sexes (Supplementary Fig. 7d), whereas the microglial cluster 3 increase was larger in females. However, neither showed a robust Sex × AD interaction. The reduction of cluster 6 could reflect depletion of this progenitor population, but because it was supported by scCODA and Milo and not by the GLMM, we treat it as tentative. In Visium, cluster 1 was enriched, although not significantly, in AD gray and white matter, most strongly in female white matter (Supplementary Fig. 8f), which the gray-matter-biased snRNA-seq dissections may under-sample.

Within cluster 1, extracellular matrix, collagen, and DNA repair pathways were lower in females (Fig. 8g), and neurodegeneration, FOXO, p53, and RHO GTPase pathways higher in *APOE-ε3/ε4* carriers (Fig. 8h). We treat these as hypotheses for functional work, since few individual genes reached significance in cluster 1. Most per-cluster Late AD DEGs fell within cluster 0, the immediate early gene cluster (Fig. 8d). Finally, although human genetics implicates the oligodendrocyte lineage in AD risk^94,95^, whether the OPC states described here link this genetic risk to AD pathology remains to be tested.

*APOE-ε3/ε4* altered at most 39 genes in any cell type, yet it produced the most pathway changes in microglia (Figs. 2c and 3d), indicating coordinated, low-amplitude shifts that gene set enrichment detects but per-gene significance thresholds miss. In microglia, interferon and innate immune pathways were strongest in female and Non-AD carriers, and TNF-α, mTORC1 and hypoxia pathways in Late AD carriers (Fig. 3d). In OPCs, *APOE-ε3/ε4* pathway changes were weaker than in microglia and concentrated in Intermediate AD carriers (Fig. 6d). *APOE-ε3/ε4* did not change the proportion of any microglial or OPC cluster, and since 26% of donors were carriers, we could exclude large effects on abundance. Within the limits of our power, *APOE-ε4* heterozygosity changes the gene expression of existing states rather than their abundance. We did not interpret *APOE-ε4/ε4* on its own, as 10 of its 13 donors were in Late AD and only one was Non-AD. *APOE-ε4* also acts through astrocytes, oligodendrocytes^54^, the vasculature^5^, and iPSC-derived glia^96^, so its effects possibly extend beyond the programs described here.

Since scCODA is compositional and requires a reference cluster, a real increase in one cluster forces apparent decreases in others. The beta GLMM, on the other hand, tests each cluster without a reference and with random donor effects, which makes it more conservative. Both depend on Leiden clusters, whereas Milo is cluster-free and provides an orthogonal check, so we considered effects significant in only one method as tentative (OPC clusters 3, 4, and 6). OPC cluster 1 was not significant in SEA-AD or Fujita alone. The GLMM estimates were positive in both (Supplementary Fig. 7e). Hence, the direction of the effect was consistent across cohorts. Cluster proportions can also be affected by technical factors, such as which part of the tissue block was sampled and how well nuclei of each cell type survive isolation. Pooling many donors reduces, but does not remove, these effects.

Our study has several limitations. The data are post-mortem, cross-sectional, and from one region; while microglial AD states appear to be region-general^63,97^, the OPC states remain untested elsewhere. Pseudotime orders nuclei by similarity, rather than time. Most donors are white and from ROSMAP; OPC cluster 1 did not reach significance in SEA-AD or Fujita alone, and 207 donors are shared between MIT-ROSMAP and Fujita. The Visium signal for OPC cluster 1 showed only a trend (FDR 0.06–0.07), whereas microglial clusters 0 and 3 were significant. In addition, snRNA-seq captures only nuclear transcripts, and glial profiles are affected by ambient RNA^98,99^. Larger snRNA-seq cohorts from non-white donors, such as the multi-ethnic AMP-AD 2.0 cohort in which we detected both microglial and OPC signatures (Supplementary Figs. 5e and 8e), and single-cell spatial methods such as MERFISH and Xenium will be needed to test whether these states generalize across ancestries and to place them relative to plaques, tangles, and white matter.

Since microglial clusters 0 and 3 and OPC cluster 1 all expand with AD, a ligand–receptor analysis between these states could reveal how microglia and OPCs communicate in AD. Independent cohorts at the protein level will also be essential for validating changes in OPC clusters 1 and 6.

Microglia and OPCs are the two least abundant glial cell types in the human cortex. Yet the AD-associated states we identified may play important roles in AD pathogenesis. Several of these changes, including the expansion of microglial clusters 0 and 3 and the shift of OPCs toward the cluster 1 state, were already present at intermediate stages of pathology. Sex and *APOE-ε4* also acted on these states in different ways: female brains had more complement-high cluster 0 microglia independent of AD stage, whereas *APOE-ε4* heterozygosity changed the transcriptional programs of these states rather than their abundance. Continuing to study how these glial states interact with one another and with vulnerable neuronal populations, such as Pvalb interneurons, will yield a better mechanistic understanding of how sex and *APOE-ε4* shape AD. These studies could reveal biomarkers of early-stage alterations amenable to intervention and may help tailor these interventions to sex and *APOE* genotype.

## METHODS

### Donor selection and metadata integration

Raw count matrices from the three snRNA-seq datasets (ROSMAP/MIT PFC427^65^, ROSMAP/Fujita DLPFC^67^, and SEA-AD DLPFC^66^) were loaded as AnnData objects in Scanpy^100^. For the two ROSMAP-derived datasets^101^, cell-level and clinical metadata were merged onto the cell barcodes (MIT: barcode-level and clinical tables were joined on barcode and projid; Fujita: the full-atlas cell annotation table was joined on barcode, and ROSMAP clinical data were joined on individualID). SEA-AD metadata were taken directly from the provided object. Nuclei were retained only from donors carrying an *APOE-ε3/ε3*, *APOE- ε3/ε4*, or *APOE- ε4/ε4* genotype. Donors contributing fewer than 1,000 nuclei after genotype selection were excluded.

### Per-nucleus quality control

Quality-control metrics were computed with scanpy.pp.calculate_qc_metrics (log1p-transformed totals; percent of counts in the top 20 genes), with mitochondrial (MT-), ribosomal (RPS/RPL), and hemoglobin (HB, excluding HBP) genes. Low-quality nuclei were identified using a median absolute deviation (MAD) approach applied independently within each dataset. A nucleus was flagged as an outlier if any of log1p(total counts), log1p(number of detected genes), or percent counts in the top 20 genes lay more than 5 MADs from the dataset median. Nuclei were additionally flagged as mitochondrial outliers if percent mitochondrial counts exceeded 3 MADs from the median or 8% in absolute terms. All flagged nuclei were removed. We removed nuclei with fewer than 200 detected genes and genes detected in fewer than 10 nuclei.

### Doublet detection

Doublets were identified using Scrublet^102^ run separately for each donor on the raw count matrix, with genes lacking counts for that donor removed before scoring. Scrublet was run with an expected doublet rate of 0.045, a simulated doublet ratio of 2, and 15 principal components. Doublet calls used Scrublet’s automatically determined threshold on the simulated doublet score distribution; if no threshold could be determined automatically, the 90th percentile of the simulated doublet scores was used instead. Predicted doublets were removed, and the resulting singlet objects were carried forward to downstream integration.

### Cell type labeling

Cell-type annotation was performed independently for each dataset on the post-QC singlet objects. Raw counts were stored as a separate layer, and the expression matrix was normalized to 10,000 counts per nucleus and log1p-transformed in Scanpy. The 10,000 most highly variable genes were selected from the raw counts using the Seurat v3 method^103^ (scanpy.pp.highly_variable_genes, flavor= "seurat_v3"). To obtain a clustering for majority voting, the log-normalized HVG matrix was processed on GPU with rapids-singlecell: principal component analysis (50 components, no scaling), a k-nearest-neighbor graph (k = 15, 50 PCs), UMAP embedding^104^, and Leiden clustering^105^ at resolution 0.5. Nuclei were then annotated with CellTypist^106^ using the pretrained Adult_Human_PrefrontalCortex model. The classifier was applied to the full log-normalized matrix (all genes, not only HVGs), with GPU acceleration and majority voting enabled, using the Leiden clusters described above as the over-clustering for voting. For each nucleus, the majority-voting label and the CellTypist confidence score were retained as celltypist_cell_label and celltypist_conf_score.

### Harmonization of metadata and merging

Cell-level metadata from the three annotated datasets were harmonized to a common schema without modifying the expression matrices. For each dataset, the observation table was reduced to quality-control metrics, doublet scores and calls, the CellTypist label and confidence score, donor-level clinical variables, a Dataset label, a dataset-prefixed unique barcode, and a chemistry field. ROSMAP-coded variables in the MIT-ROSMAP and Fujita datasets were decoded to harmonized categories (APOE 33/34/44 to 3/3, 3/4, 4/4; msex 1/0 to Male/Female; race codes 1 to 7 to their labels; cogdx 1 to 3 to "No dementia" and 4 to 6 to "Dementia"; age at death "90+" to 90), while Braak (0 to 6) and CERAD (1 = definite to 4 = no AD) were retained in their ROSMAP numeric coding. Sequencing batch for Fujita was recovered by matching raw barcodes to the published full-atlas cell annotation table. SEA-AD columns were mapped onto the ROSMAP metadata, race was derived from the SEA-AD checkbox fields, Braak stage labels were converted to 0 to 6, and CERAD categories were mapped onto the ROSMAP scale (Frequent = 1, Moderate = 2, Sparse = 3, Absent = 4).

After concatenating the three tables, a general cell-class label was defined as the first word of the CellTypist label, neuropathological AD status was defined as Braak V or VI with CERAD ≤ 2 (moderate or frequent neuritic plaques) versus non-AD otherwise, and an AD pathology stage variable that labeled donors with Braak V/VI and CERAD 1 or 2 (frequent or moderate neuritic plaques) as "Late AD", Braak III/IV and CERAD 1 or 2 as "Intermediate AD", and other donors as "**Non-AD**". The three annotated count matrices were concatenated on disk with anndata.experimental.concat_on_disk (axis 0, inner join on genes, so that only genes present in all three datasets were retained), with a dataset-of-origin label and dataset-suffixed unique cell names. The harmonized metadata table was aligned to the merged object by barcode, and the final object (raw counts for all cells across all three datasets, with harmonized metadata) was written to disk for integration.

### Integration

The merged count matrix was integrated across the three datasets with scANVI^107^ in scvi-tools^108^, using dataset as the batch covariate and the CellTypist label as the cell-type label. The merged object was converted to the compressed sparse column format, and the 10,000 most variable genes were selected from the full merged dataset using the Scanpy cell_ranger method. Hyperparameters were tuned on a stratified subsample of 500,000 nuclei, with per-dataset nuclei numbers proportional to dataset size (capped at 200,000) and per-cell-type label proportional to abundance. Using scvi-tools autotune with Ray Tune, four configurations were tested from a search space over hidden units (384 or 512), layers (2 or 3), latent dimensionality (16, 24, or 32), dropout (0.10 to 0.25), batch size (192, 256, or 320), learning rate (5 × 10^−4^ to 1 × 10^−3^, log-uniform), and KL warm-up (20, 25, or 30 epochs). Each configuration was trained for 40 epochs and evaluated using the validation ELBO. We then used the best configuration to train the final model on the same subsample: 12 hidden units, 3 layers, 16 latent dimensions, dropout 0.166, 40 epochs.

### Integration assessment

A k-nearest-neighbor graph (k = 30) was built on the latent representation and clustered with Leiden (resolution 0.5) using RAPIDS cuML and cuGraph on an NVIDIA A10G GPU. UMAP embeddings (n_neighbors = 15, min_dist = 0.3) were computed on the latent representation with cuML. Agreement between Leiden clusters and CellTypist labels was quantified using the adjusted Rand index (ARI = 0.635) and the normalized mutual information (NMI = 0.827) across 28 clusters (modularity = 0.936). Batch mixing and cell-type coherence were assessed as the normalized Shannon entropy of cohort and cell-type composition within each cell’s 30-nearest-neighbor set (mean 0.552 and 0.060, respectively). The trained model was then applied to all nuclei to obtain a 16-dimensional scANVI latent representation and predicted labels for downstream clustering.

### Label transfer

SEA-AD cell type taxonomy labels^66^, available for the SEA-AD nuclei, were transferred to all nuclei by k-nearest-neighbor majority vote in the integrated latent space. Per-cell confidence of the transferred label was defined as the fraction of neighbors supporting the assigned label. Transfer accuracy, estimated by holding out 20% of labeled nuclei, was 98.7% for Class, 96.1% for Subclass, and 87.2% for Supertype (after exclusion of the contaminated categories). Subclass assignments were used in all downstream analyses; among transferred nuclei, the median confidence was 1.00, and 97.4% had confidence values exceeding 0.6. The 24 transferred subclasses were grouped into the 16 cell types analyzed here (Chandelier with Pvalb; Endo with VLMC as Vascular; L6 CT with L6b; L6 IT with L6 IT Car3; Lamp5 with Lamp5 Lhx6; Sncg with Pax6; Sst with Sst Chodl).

### Pseudobulk differential gene expression

Counts were aggregated into pseudobulk profiles per donor, sex, age at death, post-mortem interval (PMI), *APOE* genotype, AD pathology stage, and dataset. Each donor contributed one pseudobulk profile per cell type: for the 207 donors profiled in both MIT-ROSMAP and Fujita, nuclei from the two datasets were summed, and the donor was assigned to the dataset that contributed most of its nuclei. Before modeling, pairwise associations among candidate covariates were measured on a common [0,1] scale (absolute Spearman correlation, bias-corrected Cramér’s V, or correlation ratio η, depending on variable types). The main biological covariates were near-orthogonal (all pairwise associations ≤ 0.23), supporting joint inclusion. Braak and CERAD were highly redundant with the AD pathology stage (0.82–0.84) and were kept only as alternative disease encodings, not as covariates. The only strong technical associations were between dataset of origin and per-sample quality metrics (total counts, 0.59; mitochondrial fraction, 0.53; cell number, 0.51), which are absorbed by including dataset as a covariate in every model. As age^109,110^ and PMI^111,112^ are established biological and technical sources of variation in microglial expression, they were also included in the model. Differential expression was assessed using edgeR^113^. Pseudobulk count matrices were assembled into a DGEList, and library sizes were normalized using the trimmed mean of M-values (TMM) method^114^ (calcNormFactors). For each contrast, a design matrix was constructed from the model formula, gene-wise dispersions were estimated (estimateDisp), and a quasi-likelihood negative-binomial generalized linear model was fitted (glmQLFit). The coefficient of interest was tested with the quasi-likelihood F-test^115^ (glmQLFTest). Genes were ranked by topTags, and significance was assessed at a Benjamini–Hochberg false discovery rate^116^ (FDR) < 0.05. No fold-change threshold or expression filter was applied; mitochondrial and ribosomal protein genes (65 genes) were removed before testing, leaving 9,935 genes per cell type. The following contrasts were tested, each adjusting for dataset, sex, age at death, and PMI unless otherwise noted:

- *APOE-ε3/ε4* vs *APOE-ε3/ε3* adjusting for AD pathology stage (∼ Dataset + Sex + AD_path + Age_Death + pmi + APOE_Genotype).
- *APOE-ε4/ε4* vs *APOE-ε3/ε3* (∼ Dataset + Sex + Age_Death + pmi + APOE_Genotype). Within the *APOE-ε4/ε4* vs *APOE-ε3/ε3* stratum, genotype and AD pathology stage were nearly collinear: 10 of the 13 *APOE-ε4/ε4* donors were Late AD, and only 1 was Non-AD. The AD pathology stage was therefore omitted from this contrast, whereas the *APOE-ε3/ε4* vs *APOE-ε3/ε3* stratum spanned all pathology stages, permitting its inclusion.
- Female vs Male, adjusting for both *APOE* genotype and AD pathology stage (∼ Dataset + APOE_Genotype + AD_path + Age_Death + pmi + Sex).
- Late AD vs Non-AD and Intermediate AD vs Non-AD, each adjusting for *APOE* genotype (∼ Dataset + Sex + APOE_Genotype + Age_Death + pmi + AD_path). Late AD vs Intermediate AD, with the same covariate structure.

Reference levels were set explicitly (*APOE-ε3/ε3* for *APOE* genotype, Male for sex, Non-AD or Intermediate AD for pathology) so that positive log-fold-changes denote up-regulation in the test group.

### Gene set enrichment analysis (GSEA)

Pathway enrichment was performed on each differential-expression result using the pre-ranked GSEA algorithm^117^ implemented in gseapy^118^ (gseapy.prerank). For each contrast, genes were ranked by a signed significance score, sign(log-fold-change) × −log_10_(P-value), with P-values clipped to a minimum of 1×10^−300^ to avoid infinities. Ranked lists were tested against four gene-set libraries: GO Biological Process, KEGG, Reactome Pathways, and MSigDB Hallmark^119^. Enrichment was assessed with 1,000 permutations and a fixed random seed (42) for reproducibility. Normalized enrichment scores (NES) and FDR q-values were retained for each term, and pathways with FDR q < 0.05 were considered significantly enriched.

### scVI integration of microglia or OPCs

Before subclustering microglia and OPCs, the cell type-specific objects were reintegrated using a single-cell variational inference (scVI) model^120^ applied to the raw count matrix, following an approach adapted from the SEA-AD reference workflow. Before model setup, continuous covariates (total_counts, Age_Death, pmi, pct_counts_mt) were coerced to numeric float32 values, and categorical covariates (chemistry), together with the batch (dataset) and label (leiden_scanvi_1) keys, were cast to explicit categorical types. Cells with missing values in any continuous covariate were removed. The scVI model was configured to condition on dataset as the batch key and leiden_scanvi_1 as the cell-label key, with chemistry supplied as an additional categorical covariate and the four covariates above as continuous covariates, thereby regressing out technical and demographic confounders during latent-space learning. The model used a 30-dimensional latent space, a two-layer encoder/decoder architecture, a negative-binomial gene-likelihood, and gene-label dispersion (allowing per-label dispersion estimation). The model was trained for up to 200 epochs with early stopping (validation checked every epoch) and a batch size of 1,024 on CPU. The resulting 30-dimensional latent representation was stored in the AnnData object (X_scVI_mic), and both the integrated object and the trained model were saved for downstream analysis.

### Neighborhood graph construction, Leiden clustering, and UMAP

Using the scVI latent representation (X_scVI_mic) as input, k-nearest-neighbor graphs were constructed in scanpy across two neighborhood sizes (k = 15 and k = 30). For each graph, Leiden community detection was performed at three resolutions (0.25, 0.5, and 1.0) to evaluate clustering stability across granularities. Clustering assignments and per-graph UMAP coordinates were retained in the AnnData object for selection of the final clustering solution.

### Differential abundance analysis with scCODA

Single-cell cluster proportions are compositional: each cluster’s fraction is constrained to sum to one across a sample, so an increase in one population necessarily forces apparent decreases in others. Therefore, differential abundance was assessed using scCODA (single-cell compositional data analysis)^121^. This method explicitly models this dependency rather than testing each cluster’s proportion in isolation, using cell-type counts per sample with a hierarchical Dirichlet-multinomial model and Bayesian inference. Counts were aggregated per donor (Donor_ID) over the microglial Leiden clusters derived from the scVI embeddings, and analyses were repeated across the panel of clustering solutions (neighborhood sizes k = 15 and k = 30; resolutions 0.25, 0.5, and 1.0) to confirm robustness of the findings to clustering granularity. A per-donor covariate table was constructed by collapsing cell-level metadata into a single row per donor. Continuous covariates (such as age at death, post-mortem interval) were z-score standardized, and categorical covariates (AD stage, sex, *APOE* genotype, and dataset of origin) were encoded with treatment-level contrasts (reference level). Compositional effects were modeled with the formula:

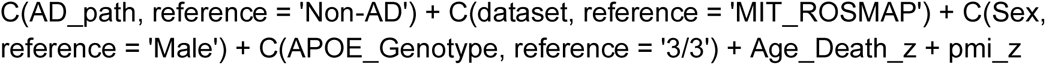

so that differential abundance was estimated for each AD stage relative to Non-AD donors while adjusting for sex, *APOE* genotype, dataset of origin, age, and post-mortem interval. Because scCODA requires a fixed reference cell type, a cluster was chosen as the reference if it was compositionally stable at that Leiden resolution.

Posterior inference was performed by Hamiltonian Monte Carlo, drawing 6,000 samples after 2,000 burn-in iterations (30 leapfrog steps, step size 0.01, where specified). For each effect, scCODA returns a posterior inclusion probability and a model-averaged log2-fold change. All random seeds (Python, NumPy, TensorFlow) were fixed, and TensorFlow deterministic operations were enabled to ensure reproducibility. To complement scCODA’s internal credible-effect threshold (which sets the discovery threshold by controlling the expected false discovery rate at 0.05), we additionally derived frequentist false discovery rate (FDR) estimates. For each effect, a pseudo p-value was defined as 1 − (posterior inclusion probability), and Benjamini–Hochberg correction was applied across tests using statsmodels.stats.multitest.multipletests (method=’fdr_bh’, α = 0.05). BH correction was applied both within each clustering resolution and across the full pool of tests (across all Leiden resolutions and across neighborhood sizes). Effects with BH-adjusted FDR < 0.05 were considered significant.

### Independent Cluster Proportion Validation Using Mixed-Effects Regression

To independently validate compositional findings under a distinct statistical framework, donor-level cluster proportions were modeled using beta regression with a logit link function. Beta regression has been applied to validate single-cell compositional findings in AD cortex⁷, and we adopted this framework in a Bayesian mixed-effects form (per-donor random intercept) to complement the scCODA analysis. For donor i and cluster k,

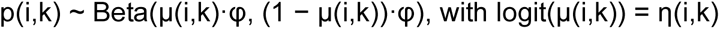

with linear predictor

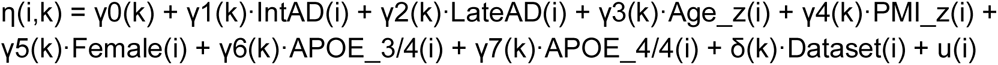

where IntAD(i) and LateAD(i) are indicators for intermediate- and late-stage AD (reference: Non-AD); Female(i) is coded relative to male; APOE_3/4 and APOE_4/4 are coded relative to the 3/3 genotype; Age_z and PMI_z are z-standardized age at death and post-mortem interval; and Dataset(i) denotes dataset dummies (FUJITA, SEAAD; reference MIT-ROSMAP), included in the pooled model to match the scCODA dataset coding and omitted in the per-dataset models. u(i) is a donor-level random intercept, u(i) = u_tilde(i)·σ_u (non-centered parameterization). The beta distribution was parameterized with a shared precision parameter φ, such that α(i,k) = μ(i,k)·φ and β(i,k) = (1 − μ(i,k))·φ. Models were estimated using Bayesian Hamiltonian Monte Carlo sampling. Posterior distributions for each coefficient were summarized by posterior means and 95% credible intervals, and two-sided posterior tail probabilities were computed as p(k) = 2 × min(Pr(γj(k) > 0), Pr(γj(k) < 0)) for coefficient j. Benjamini–Hochberg FDR correction was applied once across the entire pool of tests (all clustering resolutions × clusters × covariate contrasts); for the per-dataset analysis, the model was refit within each dataset (MIT-ROSMAP, SEA-AD, Fujita) with covariates re-standardized within each dataset, and BH correction was applied separately within each dataset at q = 0.05. Forest plots show, for each cluster, the estimated effect of AD status, sex, or APOE_Genotype on cluster abundance from both methods on the log-ratio scale: the scCODA posterior log-fold-change and the GLMM posterior mean coefficient with its 95% credible interval.

### Differential abundance using Milo

Differential abundance was tested separately in microglia and OPCs with miloR^122^ (v2.6.0). Samples were defined as donor × dataset, and samples with fewer than 10 nuclei were removed. kNN graphs created 7,121 microglial and 6,226 OPC neighborhoods. Each neighborhood was assigned to a specific cluster if at least 70% of its nuclei belonged to that cluster. TMM-normalized neighborhood counts were modeled with edgeR quasi-likelihood GLMs (∼ dataset + Sex + APOE + age + PMI + AD_path), with Intermediate and Late AD contrasted against Non-AD and females against males. Inference was performed at the cluster level against an empirical null from 200 donor-level permutations of the test label within dataset stratification. The cluster statistic was the median neighborhood log fold change; empirical P-values were BH-adjusted across clusters within each contrast.

### Pseudotime analysis of OPCs (Slingshot)

We modeled the transition from OPC cluster C1 to C6 using the 44,162 nuclei in these two clusters (558 donors). A new k-nearest-neighbor graph (k = 15) and UMAP (n.neighbors = 15, min.dist = 0.3) were computed from the 30-dimensional scVI latent representation (X_scVI_opc) of this subset. Slingshot^76^ (v2.18.0) was fitted using C1 as the start cluster and C6 as the end cluster and pseudotime was scaled to [0, 1]. Associations with pathology were tested with linear mixed models (lme4/lmerTest)^123,124^ using the model pseudotime ∼ AD_path + APOE + Sex + Age + PMI + Dataset + (1 | Donor). The P values in Fig. 7f are from a linear model of donor-mean pseudotime with the same fixed effects, restricted to the 486 donors with at least 10 nuclei in the two clusters.

### Spatial transcriptomics (Visium)

We reanalyzed the Visium data of Miyoshi et al.^75^ (GSE233208). Sporadic AD sections were kept (29 donors: 10 control, 19 AD). Spots with fewer than 200 UMIs or 100 genes were removed. The authors’ BayesSpace^125^ layer annotations were grouped into gray matter (L1–L6b) and white matter (WM1–3). Counts were summed per donor and compartment, and were analyzed using edgeR quasi-likelihood models (∼0 + Diagnosis + Sex + Age + RIN + batch + log10(UMI) + %MT), comparing AD with Non-AD. For preranked GSEA (gseapy; 1,000 permutations), genes were ranked by sign(log2FC) × −log10(P); these fits were additionally adjusted for cell type proportion.

### Gene-regulatory network inference

Regulons were inferred with pySCENIC^126,127^ (v0.12.1) from raw counts. GRNBoost2^128^ was run on nuclei subsampled proportionally within APOE × sex × AD-stage strata, using 1,892 human TFs. Regulon activity was scored on all nuclei with AUCell. Cluster-specific regulons were identified with Mann–Whitney tests on per-cell AUC (BH-adjusted). They were confirmed at the donor level by paired Wilcoxon tests on per-donor mean AUC (≥ 20 nuclei per cluster). The same pipeline was applied to 141,435 OPC nuclei (182 regulons). For OPCs, associations with AD stage were tested using per-donor mean AUC with limma^129^ (∼AD_path + Dataset + Sex + APOE + Age + PMI).

### Validation in an independent snRNA-seq cohort

We tested whether the microglial and OPC cluster signatures are also present in an independent dataset: the AMP-AD 2.0 single-nucleus cohort of African American, Latin, and non-Latin White donors^74^ (Luquez et al., 2026), downloaded from the AD Knowledge Portal (Synapse ID syn53649093). We analyzed the OPC (69,600 nuclei from 144 donors) and microglial subsets separately in R (v4.5.2) with Seurat^130^ (v5.5.1). Counts were log-normalized, and all 22,009 genes, rather than only highly variable features, were scaled and used for PCA. UMAP was computed from the first 15 principal components, as indicated by the elbow plot. Per-nucleus signature scores were calculated with AddModuleScore^131^ and shown on the UMAP. For each cluster (microglial clusters 0 and 3, OPC clusters 1 and 6), the signature was the top 100 genes from a one-vs-rest differential expression test of that cluster against all other nuclei of the same cell type in the atlas (scanpy rank_genes_groups, Wilcoxon).

## Supplementary Figures

**Supplementary Figure 1. Atlas quality control and integration assessment.**

(a) Median UMIs per nucleus per donor by AD pathology stage and sex in each cohort, with P values for stage and sex.

(b) scIB batch-correction and biological-conservation metrics before (unintegrated, PCA) and after (integrated, scANVI) integration. Batch-correction scores are expected to rise with integration, whereas bio-conservation scores should stay similar.

(c) Cohort-mixing entropy over the 30 nearest neighbors per cell type, before and after integration; dashed, perfect mixing.

(d) Nuclei per donor (% of the donor’s nuclei) for each cell type by cohort (FUJITA n = 367, MIT-ROSMAP n = 357, SEA-AD n = 66 donors).

**Supplementary Figure 2. Cohort composition, nucleus QC, donor covariates, and cohort robustness of pseudobulk effects.**

(a) The 582 donors and 3.98 M nuclei used for differential expression (one donor with a PMI of 85 h and 212,646 nuclei not assigned to one of the 16 cell types were excluded; donors profiled in two datasets are counted in the dataset that contributed most of their nuclei), by dataset, AD pathology stage, sex, and *APOE* genotype.

(b) Nuclei per cell type by dataset, nuclei per donor, and UMIs, genes, and % mitochondrial counts per nucleus by dataset.

(c) Association between donor covariates and QC metrics: Spearman ρ, with binary (female) and ordinal (*APOE-ε4* dosage, AD stage, Braak) covariates coded numerically (n = 582 donors); for dataset, a nominal variable, the correlation ratio η is shown.

(d) Pearson correlation between the pooled logFC and the logFC fitted in each dataset alone, for Intermediate AD, Late AD, and Female vs Male.

(e) Pearson correlation of logFC per cell type between the APOE contrasts and the AD and sex contrasts.

**Supplementary Figure 3. Microglia hub cohort composition and stratified differential expression.**

(a) Donors and microglia/PVM nuclei by dataset, AD pathology stage, sex, and *APOE* genotype.

(b) Number of DEGs (FDR < 0.05) shared between pooled and stratified comparisons, for up-regulated (289 genes) and down-regulated (276 genes) genes. Diagonal: genes unique to that comparison.

(c) logFC of the 26 *APOE-ε3/ε4* vs *APOE-ε3/ε3* DEGs (FDR < 0.05 in any stratum) by sex and by AD stage, with the pooled comparison. Dots, FDR < 0.05.

(d) logFC of the 115 Female vs Male DEGs (FDR < 0.05 in any AD stage) by AD stage, with the pooled comparison.

**Supplementary Figure 4. Microglial clusters by dataset, donor covariates and quality metrics, and stratified compositional effects.**

(a) UMAP of the microglia hub per dataset (MIT-ROSMAP n = 72,294; SEA-AD n = 30,256; FUJITA n = 55,114 nuclei), colored by the 12 Leiden clusters.

(b) Post-mortem interval, age at death, mitochondrial counts (%) and total counts per nucleus in each cluster.

(c, d) AD pathology effects on cluster 0 (c) and cluster 3 (d), fitted separately in each dataset; shaded row, all datasets pooled.

(e) Sex × AD pathology interaction effects (Female − Male) on cluster proportions.

(f) Cluster proportion effects of CERAD 1 (definite) vs 4 (none).

In c–f, diamonds are scCODA, circles are the beta GLMM, and filled symbols are FDR < 0.05.

**Supplementary Figure 5. Gene family, pathway, and regulon profiles for all microglial clusters.**

(a) Z-scored mean expression of the gene families of Fig. 5a across all 12 clusters. Dot size, % expressing.

(c) Top five GO Biological Process terms per cluster (Enrichr). Dark outline, top five of the cluster; light, adjusted P < 0.05 but not in the top five.

(d) Monocyte, border-associated macrophage, and microglia markers across clusters (nuclei per cluster in labels).

(e) Top five pySCENIC regulons per cluster (Δ mean AUCell vs all other cells). Black box, FDR < 0.05 in that cluster (BH).

(f) Cluster 0 and cluster 3 top-100 marker module scores on the UMAP of 108,215 microglia from an independent cohort (AMP-AD 2.0, syn53649093; Luquez et al., 2026).

(g) GSEA normalized enrichment score (NES) of the cluster 0 and 3 top-100 marker sets in gray- and white-matter Visium spots (GSE233208; Miyoshi et al., 2024) across six contrasts; rows below the line, sex-stratified fit. Asterisks, FDR within each signature: * < 0.05, ** < 0.01, *** < 0.001.

**Supplementary Figure 6. OPC hub cohort composition and stratified differential expression.**

(a) Donors (n = 578) and OPC nuclei (n = 141,435) by dataset, AD pathology stage, sex, and *APOE* genotype.

(b) Number of DEGs (FDR < 0.05) shared between pooled and stratified comparisons, for up-regulated (594 genes) and down-regulated (670 genes) genes. Diagonal, genes unique to that comparison.

(c) logFC of *APOE-ε3/ε4* vs *APOE-ε3/ε3* DEGs (FDR < 0.05 in any stratum) by sex and by AD stage, with the pooled comparison. Dots, FDR < 0.05.

(d) logFC of the 146 Female vs Male DEGs (FDR < 0.05 in any AD stage) by AD stage, with the pooled comparison.

**Supplementary Figure 7. OPC clusters by dataset, donor covariates and quality metrics, and stratified compositional effects for clusters 1 and 6.**

(a) UMAP of the OPC hub per dataset (MIT-ROSMAP n = 75,897; SEA-AD n = 23,528; FUJITA n = 42,010 nuclei), colored by the 11 Leiden clusters.

(b) Cluster composition (% of nuclei) by dataset, AD pathology stage, sex, and *APOE* genotype.

(c) Post-mortem interval, age at death, mitochondrial counts (%) and total counts per nucleus in each cluster.

(d) AD pathology effects on clusters 1 and 6, fitted separately in male and female donors.

(e, f) AD pathology effects on cluster 1 (e) and cluster 6 (f), fitted separately in each dataset; shaded row, all datasets pooled (as in Fig. 7a).

In d–f, diamonds are scCODA, circles are the beta GLMM, and filled symbols are FDR < 0.05.

**Supplementary Figure 8. Lineage stage, pathway, identity, and regulon profiles of the OPC clusters.**

(a) logFC of clusters 1, 6, and 9 vs all other OPCs for the curated genes of Fig. 8a, with the oligodendrocyte vs OPC reference row.

(b) Top five GO Biological Process terms per cluster (Enrichr). Dark outline, top five of the cluster; light, adjusted P < 0.05 but not in the top five.

(c) OPC-identity and neuron-identity markers across OPC clusters (nuclei per cluster in labels), compared with excitatory and inhibitory atlas neurons.

(d) Top five SCENIC regulons per cluster (Δ mean AUCell vs all other OPCs). Black box, FDR < 0.05 in that cluster (BH).

(e) Module scores for the cluster 1 (left) and cluster 6 (right) top-100 marker sets on the OPC UMAP of an independent validation snRNA-seq dataset using AMP-AD 2.0 (69,600 nuclei; Seurat AddModuleScore). Color, module score (viridis, clipped to the 2nd–98th percentile).

(f) Preranked GSEA of the cluster 1 and cluster 6 top-100 marker sets in gray and white matter pseudobulks from a Visium spatial transcriptomics cohort from Miyoshi et al 2024. Contrasts: AD vs Control, Female vs Male, Braak 5–6 vs 0–2, AD vs Control within females and within males, and Sex × AD interaction. Asterisks, GSEA FDR (Benjamini–Hochberg): * < 0.05, ** < 0.01, *** < 0.001.

