## Supplementary figures and images for "Integrated single-nucleus atlas reveals sex- and *APOE-ε4*-dependent glial states in Alzheimer’s disease"

### SupplementaryFigures

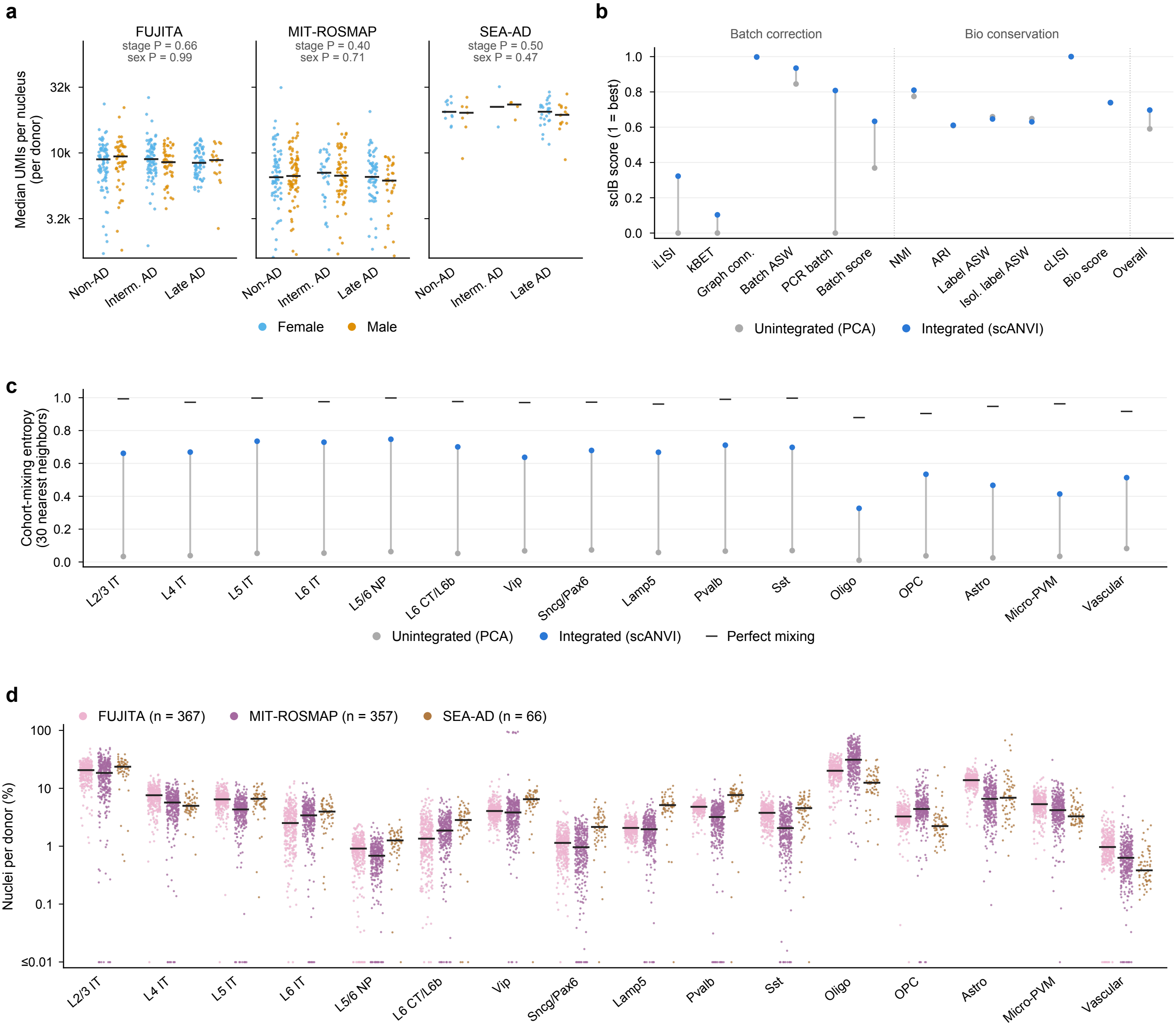


a
FUJITA
stage P = 0.66
sex P = 0.99
MIT-ROSMAP
stage P = 0.40
sex P = 0.71
SEA-AD
stage P = 0.50
sex P = 0.47
Median UMIs per nucleus (per donor)
32k
10k
3.2k
Non-AD
Interm. AD
Late AD
Non-AD
Interm. AD
Late AD
Non-AD
Interm. AD
Late AD
Female
Male
b
Batch correction
Bio conservation
scIB score (1 = best)
1.0
0.8
0.6
0.4
0.2
0.0
iLISI
kBET
Graph conn.
Batch ASW
PCR batch
Batch score
NMI
ARI
Label ASW
Isol. label ASW
cLISI
Bio score
Overall
Unintegrated (PCA)
Integrated (scANVI)
c
Cohort-mixing entropy (30 nearest neighbors)
1.0
0.8
0.6
0.4
0.2
0.0
L2/3 IT
L4 IT
L5 IT
L6 IT
L5/6 NP
L6 CT/L6b
Vip
Sncg/Pax6
Lamp5
Pvalb
Sst
Oligo
OPC
Astro
Micro-PVM
Vascular
Unintegrated (PCA)
Integrated (scANVI)
Perfect mixing
d
FUJITA (n = 367)
MIT-ROSMAP (n = 357)
SEA-AD (n = 66)
Nuclei per donor (%)
100
10
1
0.1
≤0.01
L2/3 IT
L4 IT
L5 IT
L6 IT
L5/6 NP
L6 CT/L6b
Vip
Sncg/Pax6
Lamp5
Pvalb
Sst
Oligo
OPC
Astro
Micro-PVM
Vascular

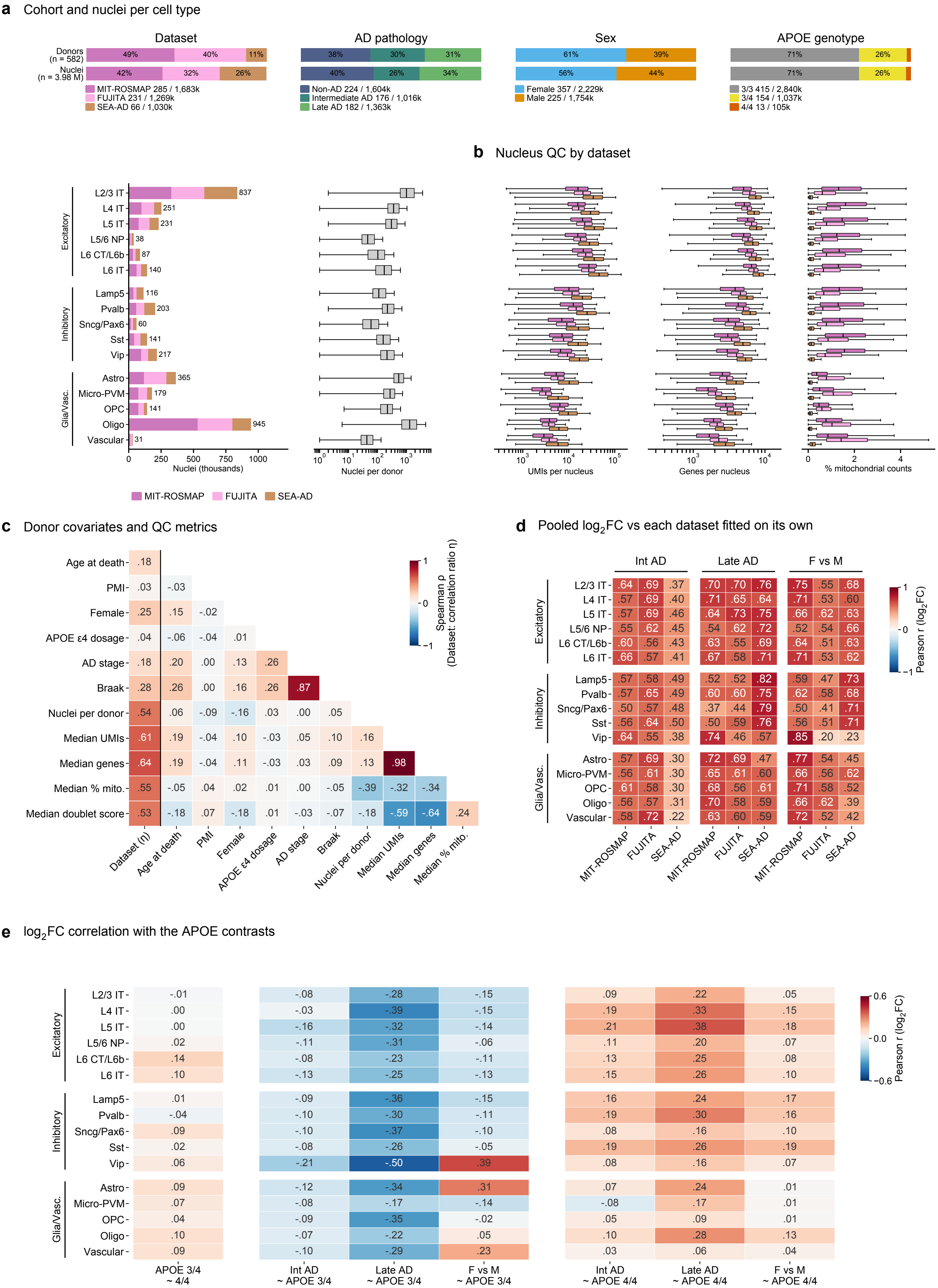

a Cohort and nuclei per cell type
Donors (n = 582)
Nuclei (n = 3.98 M)
Dataset
49% 40% 11%
42% 32% 26%
MIT-ROSMAP 285 / 1,683k
FUJITA 231 / 1,269k
SEA-AD 66 / 1,030k
AD pathology
38% 30% 31%
40% 26% 34%
Non-AD 224 / 1,604k
Intermediate AD 176 / 1,016k
Late AD 182 / 1,363k
Sex
61% 39%
56% 44%
Female 357 / 2,229k
Male 225 / 1,754k
APOE genotype
71% 26%
71% 26%
3/3 415 / 2,840k
3/4 154 / 1,037k
4/4 13 / 105k
Excitatory
L2/3 IT 837
L4 IT 251
L5 IT 231
L5/6 NP 38
L6 CT/L6b 87
L6 IT 140
Inhibitory
Lamp5 116
Pvalb 203
Sncg/Pax6 60
Sst 141
Vip 217
Glia/Vasc.
Astro 365
Micro-PVM 179
OPC 141
Oligo 945
Vascular 31
0 250 500 750 1000
Nuclei (thousands)
$10^0$ $10^1$ $10^2$ $10^3$
Nuclei per donor
MIT-ROSMAP
FUJITA
SEA-AD
b Nucleus QC by dataset
$10^3$ $10^4$ $10^5$
UMIs per nucleus
$10^3$ $10^4$
Genes per nucleus
0 2 4
% mitochondrial counts
c Donor covariates and QC metrics
Age at death .18
PMI .03 -.03
Female .25 .15 -.02
APOE ε4 dosage .04 -.06 -.04 .01
AD stage .18 .20 .00 .13 .26
Braak .28 .26 .00 .16 .26 .87
Nuclei per donor .54 .06 -.09 -.16 .03 .00 .05
Median UMIs .61 .19 -.04 .10 -.03 .05 .10 .16
Median genes .64 .19 -.04 .11 -.03 .03 .09 .13 .98
Median % mito. .55 -.05 .04 .02 .01 .00 -.05 -.39 -.32 -.34
Median doublet score .53 -.18 .07 -.18 .01 -.03 -.07 -.18 -.59 -.64 .24
Dataset (η)
Age at death
PMI
Female
APOE ε4 dosage
AD stage
Braak
Nuclei per donor
Median UMIs
Median genes
Median % mito.
1 0 −1
Spearman ρ (Dataset: correlation ratio η)
d Pooled $\log_2$FC vs each dataset fitted on its own
Int AD
Late AD
F vs M
Excitatory
L2/3 IT .64 .69 .37 .70 .70 .76 .75 .55 .68
L4 IT .57 .69 .40 .71 .65 .64 .71 .53 .60
L5 IT .57 .69 .46 .64 .73 .75 .66 .62 .63
L5/6 NP .55 .62 .45 .54 .62 .72 .52 .54 .66
L6 CT/L6b .60 .56 .43 .63 .55 .69 .64 .51 .63
L6 IT .66 .57 .41 .67 .58 .71 .71 .53 .62
Inhibitory
Lamp5 .57 .58 .49 .52 .52 .82 .59 .47 .73
Pvalb .57 .65 .49 .60 .60 .75 .62 .58 .68
Sncg/Pax6 .50 .57 .48 .37 .44 .79 .50 .41 .71
Sst .56 .64 .50 .50 .59 .76 .56 .51 .71
Vip .64 .55 .38 .74 .46 .57 .85 .20 .23
Glia/Vasc.
Astro .57 .69 .30 .72 .69 .47 .77 .54 .45
Micro-PVM .56 .61 .30 .65 .61 .60 .66 .56 .62
OPC .61 .58 .30 .68 .56 .61 .71 .58 .52
Oligo .56 .57 .31 .70 .58 .59 .66 .62 .39
Vascular .58 .72 .22 .63 .60 .59 .72 .52 .42
MIT-ROSMAP FUJITA SEA-AD MIT-ROSMAP FUJITA SEA-AD MIT-ROSMAP FUJITA SEA-AD
1 0 −1
Pearson r ($\log_2$FC)
e $\log_2$FC correlation with the APOE contrasts
Excitatory
L2/3 IT -.01 -.08 -.28 -.15 .09 .22 .05
L4 IT .00 -.03 -.39 -.15 .19 .33 .15
L5 IT .00 -.16 -.32 -.14 .21 .38 .18
L5/6 NP .02 -.11 -.31 -.06 .11 .20 .07
L6 CT/L6b .14 -.08 -.23 -.11 .13 .25 .08
L6 IT .10 -.13 -.25 -.13 .15 .26 .10
Inhibitory
Lamp5 .01 -.09 -.36 -.15 .16 .24 .17
Pvalb -.04 -.10 -.30 -.11 .19 .30 .16
Sncg/Pax6 .09 -.10 -.37 -.10 .08 .16 .10
Sst .02 -.08 -.26 -.05 .19 .26 .19
Vip .06 -.21 -.50 .39 .08 .16 .07
Glia/Vasc.
Astro .09 -.12 -.34 .31 .07 .24 .01
Micro-PVM .07 -.08 -.17 -.14 -.08 .17 .01
OPC .04 -.09 -.35 -.02 .05 .09 .01
Oligo .10 -.07 -.22 .05 .10 .28 .13
Vascular .09 -.10 -.29 .23 .03 .06 .04
APOE 3/4 ~ 4/4
Int AD ~ APOE 3/4
Late AD ~ APOE 3/4
F vs M ~ APOE 3/4
Int AD ~ APOE 4/4
Late AD ~ APOE 4/4
F vs M ~ APOE 4/4
0.6 0.0 −0.6
Pearson r ($\log_2$FC)

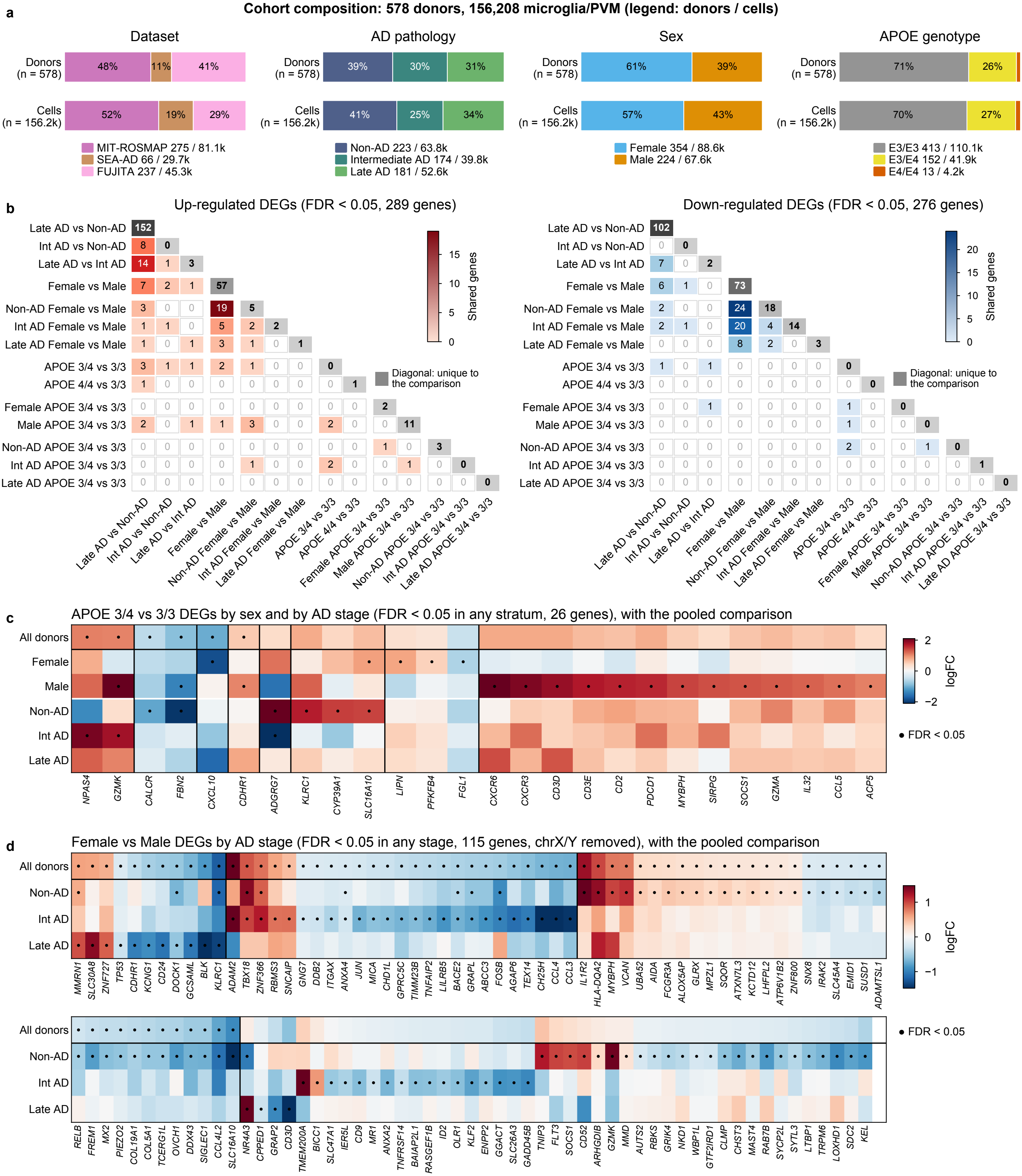

a
Cohort composition: 578 donors, 156,208 microglia/PVM (legend: donors / cells)
Dataset
Donors (n = 578)
48%
11%
41%
Cells (n = 156.2k)
52%
19%
29%
MIT-ROSMAP 275 / 81.1k
SEA-AD 66 / 29.7k
FUJITA 237 / 45.3k
AD pathology
Donors (n = 578)
39%
30%
31%
Cells (n = 156.2k)
41%
25%
34%
Non-AD 223 / 63.8k
Intermediate AD 174 / 39.8k
Late AD 181 / 52.6k
Sex
Donors (n = 578)
61%
39%
Cells (n = 156.2k)
57%
43%
Female 354 / 88.6k
Male 224 / 67.6k
APOE genotype
Donors (n = 578)
71%
26%
Cells (n = 156.2k)
70%
27%
E3/E3 413 / 110.1k
E3/E4 152 / 41.9k
E4/E4 13 / 4.2k
b
Up-regulated DEGs (FDR < 0.05, 289 genes)
Late AD vs Non-AD 152
Int AD vs Non-AD 8 0
Late AD vs Int AD 14 1 3
Female vs Male 7 2 1 57
Non-AD Female vs Male 3 0 0 19 5
Int AD Female vs Male 1 1 0 5 2 2
Late AD Female vs Male 1 0 1 3 1 0 1
APOE 3/4 vs 3/3 3 1 1 2 1 0 0 0
APOE 4/4 vs 3/3 1 0 0 0 0 0 0 0 1
Female APOE 3/4 vs 3/3 0 0 0 0 0 0 0 0 0 2
Male APOE 3/4 vs 3/3 2 0 1 1 3 0 0 2 0 0 11
Non-AD APOE 3/4 vs 3/3 0 0 0 0 0 0 0 0 0 1 0 3
Int AD APOE 3/4 vs 3/3 0 0 0 0 1 0 0 2 0 0 1 0 0
Late AD APOE 3/4 vs 3/3 0 0 0 0 0 0 0 0 0 0 0 0 0 0
Late AD vs Non-AD
Int AD vs Non-AD
Late AD vs Int AD
Female vs Male
Non-AD Female vs Male
Int AD Female vs Male
Late AD Female vs Male
APOE 3/4 vs 3/3
APOE 4/4 vs 3/3
Female APOE 3/4 vs 3/3
Male APOE 3/4 vs 3/3
Non-AD APOE 3/4 vs 3/3
Int AD APOE 3/4 vs 3/3
Late AD APOE 3/4 vs 3/3
15
10
5
0
Shared genes
Diagonal: unique to the comparison
Down-regulated DEGs (FDR < 0.05, 276 genes)
Late AD vs Non-AD 102
Int AD vs Non-AD 0 0
Late AD vs Int AD 7 0 2
Female vs Male 6 1 0 73
Non-AD Female vs Male 2 0 0 24 18
Int AD Female vs Male 2 1 0 20 4 14
Late AD Female vs Male 0 0 0 8 2 0 3
APOE 3/4 vs 3/3 1 0 1 0 0 0 0 0
APOE 4/4 vs 3/3 0 0 0 0 0 0 0 0 0
Female APOE 3/4 vs 3/3 0 0 1 0 0 0 0 1 0 0
Male APOE 3/4 vs 3/3 0 0 0 0 0 0 0 1 0 0 0
Non-AD APOE 3/4 vs 3/3 0 0 0 0 0 0 0 2 0 0 1 0
Int AD APOE 3/4 vs 3/3 0 0 0 0 0 0 0 0 0 0 0 0 1
Late AD APOE 3/4 vs 3/3 0 0 0 0 0 0 0 0 0 0 0 0 0 0
Late AD vs Non-AD
Int AD vs Non-AD
Late AD vs Int AD
Female vs Male
Non-AD Female vs Male
Int AD Female vs Male
Late AD Female vs Male
APOE 3/4 vs 3/3
APOE 4/4 vs 3/3
Female APOE 3/4 vs 3/3
Male APOE 3/4 vs 3/3
Non-AD APOE 3/4 vs 3/3
Int AD APOE 3/4 vs 3/3
Late AD APOE 3/4 vs 3/3
20
15
10
5
0
Shared genes
Diagonal: unique to the comparison
c
APOE 3/4 vs 3/3 DEGs by sex and by AD stage (FDR < 0.05 in any stratum, 26 genes), with the pooled comparison
All donors
Female
Male
Non-AD
Int AD
Late AD
NPAS4
GZMK
CALCR
FBN2
CXCL10
CDHR1
ADGRG7
KLRC1
CYP39A1
SLC16A10
LIPN
PFKFB4
FGL1
CXCR6
CXCR3
CD3D
CD3E
CD2
PDCD1
MYBPH
SIRPG
SOCS1
GZMA
IL32
CCL5
ACP5
2
0
−2
logFC
● FDR < 0.05
d
Female vs Male DEGs by AD stage (FDR < 0.05 in any stage, 115 genes, chrX/Y removed), with the pooled comparison
All donors
Non-AD
Int AD
Late AD
MMRN1
SLC30A8
ZNF727
TP53
CDHR1
KCNG1
CD24
DOCK1
GCSAML
BLK
KLRC1
ADAM2
TBX18
ZNF366
RBMS3
SNCAIP
GNG7
DDB2
ITGAX
ANXA4
JUN
MICA
CHD1L
GPRC5C
TIMM23B
TNFAIP2
LILRB5
BACE2
GRAPL
ABCC3
FOSB
AGAP6
TEX14
CH25H
CCL4
CCL3
IL1R2
HLA-DQA2
MYBPH
VCAN
UBA52
AIDA
FCGR3A
ALOX5AP
GLRX
MPZL1
SQOR
ATXN7L3
KCTD12
LHFPL2
ATP6V1B2
ZNF800
SNX8
IRAK2
SLC45A4
EMID1
SUSD1
ADAMTSL1
1
0
−1
logFC
All donors
Non-AD
Int AD
Late AD
RELB
FREM1
MX2
PIEZO2
COL19A1
COL5A1
TCERG1L
OVCH1
DDX43
SIGLEC1
CCL4L2
SLC16A10
NR4A3
CPPED1
GRAP2
CD3D
TMEM200A
BICC1
SLC47A1
IER5L
CD9
MR1
ANXA2
TNFRSF14
BAIAP2L1
RASGEF1B
ID2
OLR1
KLF2
ENPP2
GGACT
SLC26A3
GADD45B
TNIP3
FLT3
SOCS1
CD52
ARHGDIB
GZMK
MMD
AUTS2
RBKS
GRIK4
NKD1
WBP1L
GTF2IRD1
CLMP
CHST3
MAST4
RAB7B
SYCP2L
SYTL3
LTBP1
TRPM6
LOXHD1
SDC2
KEL
● FDR < 0.05

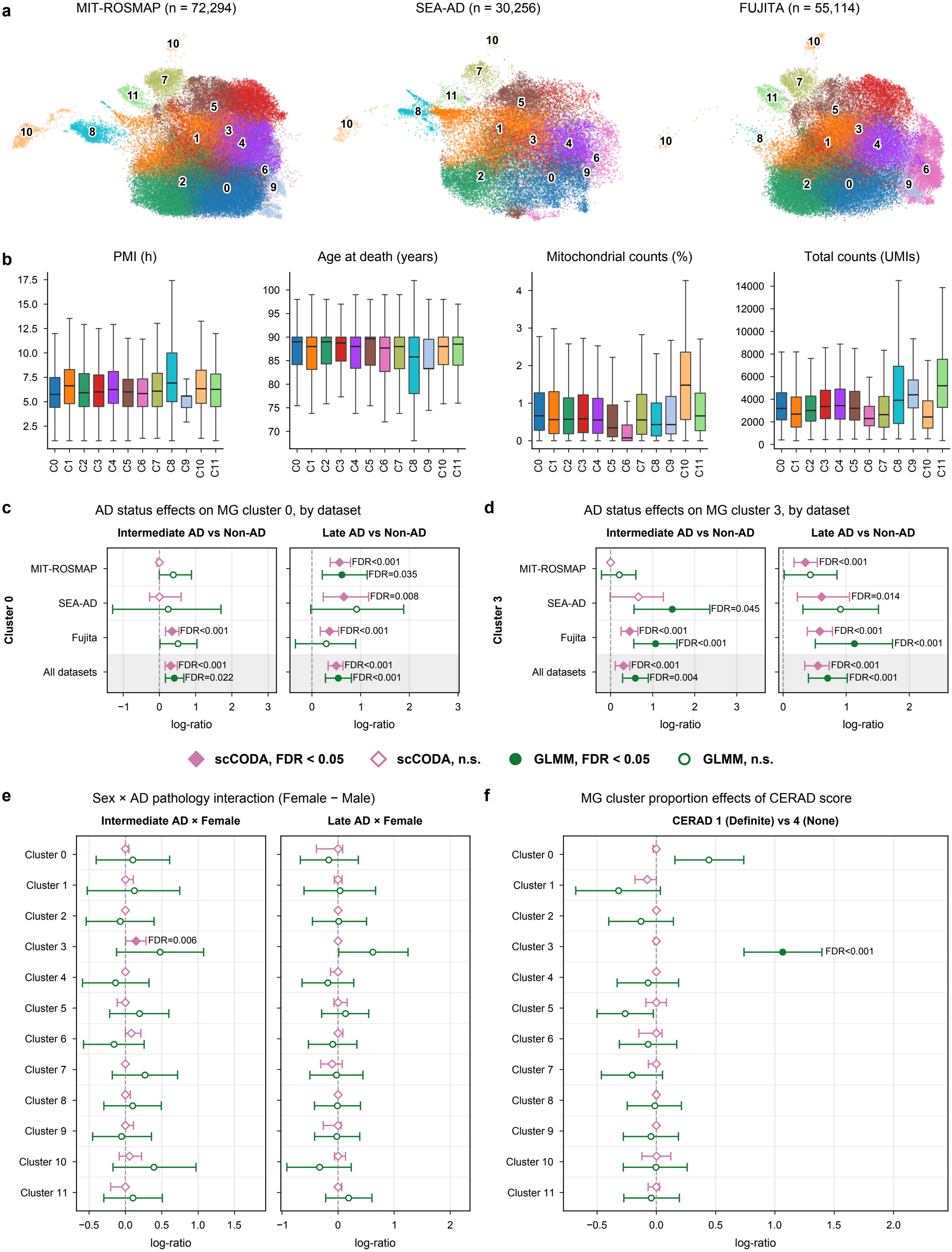


a
MIT-ROSMAP (n = 72,294)
10
7
11
5
10
8
1
3
4
6
2
0
9
SEA-AD (n = 30,256)
10
7
11
5
8
10
1
3
4
6
9
2
0
FUJITA (n = 55,114)
10
7
11
5
10
8
1
3
4
6
2
0
9
b
PMI (h)
17.5
15.0
12.5
10.0
7.5
5.0
2.5
C0 C1 C2 C3 C4 C5 C6 C7 C8 C9 C10 C11
Age at death (years)
100
95
90
85
80
75
70
C0 C1 C2 C3 C4 C5 C6 C7 C8 C9 C10 C11
Mitochondrial counts (%)
4
3
2
1
0
C0 C1 C2 C3 C4 C5 C6 C7 C8 C9 C10 C11
Total counts (UMIs)
14000
12000
10000
8000
6000
4000
2000
0
C0 C1 C2 C3 C4 C5 C6 C7 C8 C9 C10 C11
c
AD status effects on MG cluster 0, by dataset
Cluster 0
Intermediate AD vs Non-AD
MIT-ROSMAP
SEA-AD
Fujita
FDR<0.001
All datasets
FDR<0.001
FDR=0.022
−1 0 1 2 3
log-ratio
Late AD vs Non-AD
FDR<0.001
FDR=0.035
FDR=0.008
FDR<0.001
FDR<0.001
FDR<0.001
0 1 2 3
log-ratio
d
AD status effects on MG cluster 3, by dataset
Cluster 3
Intermediate AD vs Non-AD
MIT-ROSMAP
SEA-AD
FDR=0.045
Fujita
FDR<0.001
FDR<0.001
All datasets
FDR<0.001
FDR=0.004
0 1 2 3
log-ratio
Late AD vs Non-AD
FDR<0.001
FDR=0.014
FDR<0.001
FDR<0.001
FDR<0.001
FDR<0.001
0 1 2
log-ratio
scCODA, FDR < 0.05
scCODA, n.s.
GLMM, FDR < 0.05
GLMM, n.s.
e
Sex × AD pathology interaction (Female − Male)
Intermediate AD × Female
Cluster 0
Cluster 1
Cluster 2
Cluster 3
FDR=0.006
Cluster 4
Cluster 5
Cluster 6
Cluster 7
Cluster 8
Cluster 9
Cluster 10
Cluster 11
−0.5 0.0 0.5 1.0 1.5
log-ratio
Late AD × Female
−1 0 1 2
log-ratio
f
MG cluster proportion effects of CERAD score
CERAD 1 (Definite) vs 4 (None)
Cluster 0
Cluster 1
Cluster 2
Cluster 3
FDR<0.001
Cluster 4
Cluster 5
Cluster 6
Cluster 7
Cluster 8
Cluster 9
Cluster 10
Cluster 11
−0.5 0.0 0.5 1.0 1.5 2.0
log-ratio

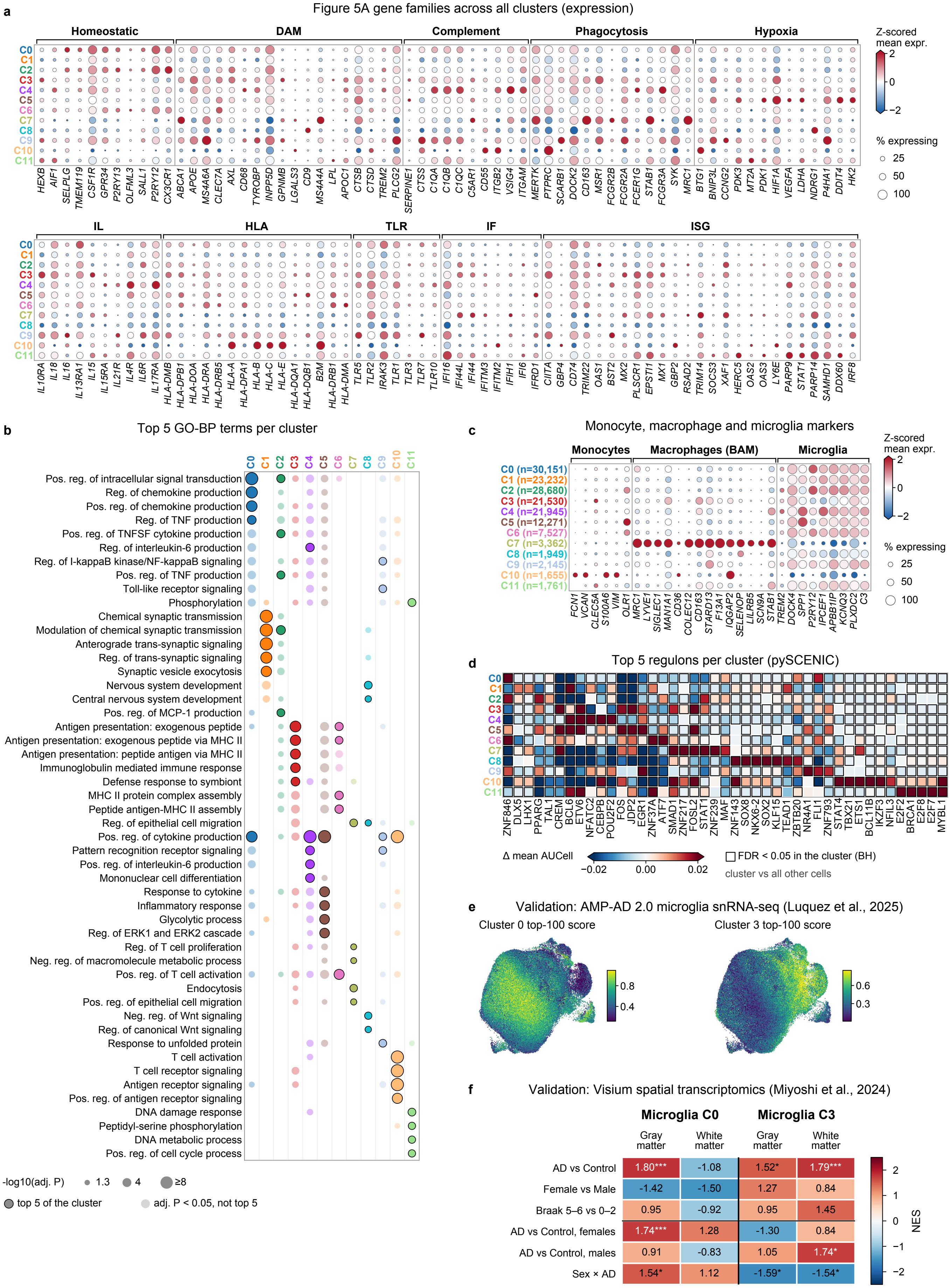

a
Figure 5A gene families across all clusters (expression)
Homeostatic
DAM
Complement
Phagocytosis
Hypoxia
C0
C1
C2
C3
C4
C5
C6
C7
C8
C9
C10
C11
HEXB AIF1 SELPLG TMEM119 CSF1R GPR34 P2RY13 OLFML3 SALL1 P2RY12 CX3CR1
ABCA1 APOE MS4A6A CLEC7A AXL CD68 TYROBP INPP5D GPNMB LGALS3 CD9 MS4A4A LPL APOC1 CTSB CTSD TREM2 PLCG2
SERPINE1 CTSS C1QA C1QB C1QC C5AR1 CD55 ITGB2 VSIG4 ITGAM
MERTK PTPRC SCARB1 DOCK2 CD163 MSR1 FCGR2B FCGR2A FCER1G STAB1 FCGR3A SYK MRC1
BTG1 BNIP3L CCNG2 PDK3 MT2A PDK1 HIF1A VEGFA LDHA NDRG1 P4HA1 DDIT4 HK2
Z-scored mean expr.
2
0
−2
% expressing
25
50
100
IL
HLA
TLR
IF
ISG
C0
C1
C2
C3
C4
C5
C6
C7
C8
C9
C10
C11
IL10RA IL18 IL16 IL13RA1 IL15 IL15RA IL21R IL4R IL6R IL17RA
HLA-DMB HLA-DPB1 HLA-DOA HLA-DRA HLA-DRB5 HLA-A HLA-DPA1 HLA-B HLA-C HLA-E HLA-DQA1 HLA-DQB1 B2M HLA-DRB1 HLA-DMA
TLR5 TLR2 IRAK3 TLR1 TLR3 TLR7 TLR10
IFI16 IFI44L IFI44 IFITM3 IFITM2 IFIH1 IFI6 IFRD1
CIITA GBP4 CD74 TRIM22 OAS1 BST2 MX2 PLSCR1 EPSTI1 MX1 GBP2 RSAD2 TRIM14 SOCS3 XAF1 HERC5 OAS2 OAS3 LY6E PARP9 STAT1 PARP14 SAMHD1 DDX60 IRF8
b
Top 5 GO-BP terms per cluster
C0 C1 C2 C3 C4 C5 C6 C7 C8 C9 C10 C11
Pos. reg. of intracellular signal transduction
Reg. of chemokine production
Pos. reg. of chemokine production
Reg. of TNF production
Pos. reg. of TNFSF cytokine production
Reg. of interleukin-6 production
Reg. of I-kappaB kinase/NF-kappaB signaling
Pos. reg. of TNF production
Toll-like receptor signaling
Phosphorylation
Chemical synaptic transmission
Modulation of chemical synaptic transmission
Anterograde trans-synaptic signaling
Reg. of trans-synaptic signaling
Synaptic vesicle exocytosis
Nervous system development
Central nervous system development
Pos. reg. of MCP-1 production
Antigen presentation: exogenous peptide
Antigen presentation: exogenous peptide via MHC II
Antigen presentation: peptide antigen via MHC II
Immunoglobulin mediated immune response
Defense response to symbiont
MHC II protein complex assembly
Peptide antigen-MHC II assembly
Reg. of epithelial cell migration
Pos. reg. of cytokine production
Pattern recognition receptor signaling
Pos. reg. of interleukin-6 production
Mononuclear cell differentiation
Response to cytokine
Inflammatory response
Glycolytic process
Reg. of ERK1 and ERK2 cascade
Reg. of T cell proliferation
Neg. reg. of macromolecule metabolic process
Pos. reg. of T cell activation
Endocytosis
Pos. reg. of epithelial cell migration
Neg. reg. of Wnt signaling
Reg. of canonical Wnt signaling
Response to unfolded protein
T cell activation
T cell receptor signaling
Antigen receptor signaling
Pos. reg. of antigen receptor signaling
DNA damage response
Peptidyl-serine phosphorylation
DNA metabolic process
Pos. reg. of cell cycle process
-log10(adj. P)
1.3
4
≥8
top 5 of the cluster
adj. P < 0.05, not top 5
c
Monocyte, macrophage and microglia markers
Monocytes
Macrophages (BAM)
Microglia
C0 (n=30,151)
C1 (n=23,232)
C2 (n=28,680)
C3 (n=21,530)
C4 (n=21,945)
C5 (n=12,271)
C6 (n=7,527)
C7 (n=3,362)
C8 (n=1,949)
C9 (n=2,145)
C10 (n=1,655)
C11 (n=1,761)
FCN1 VCAN CLEC5A S100A6 VIM OLR1
MRC1 LYVE1 SIGLEC1 MAN1A1 CD36 COLEC12 CD163 STARD13 F13A1 IQGAP2 SELENOP LILRB5 SCN9A STAB1
TREM2 DOCK4 SPP1 P2RY12 IPCEF1 APBB1IP KCNQ3 PLXDC2 C3
Z-scored mean expr.
2
0
−2
% expressing
25
50
100
d
Top 5 regulons per cluster (pySCENIC)
C0
C1
C2
C3
C4
C5
C6
C7
C8
C9
C10
C11
ZNF846 DLX5 LHX1 PPARG TAL1 CREM BCL6 ETV6 NFATC2 CEBPB POU2F2 FOS JDP2 EGR1 ZNF37A ATF7 SMAD1 ZNF217 FOSL2 STAT1 ZNF239 MAF ZNF143 SOX8 NKX6-2 SOX2 KLF15 TEAD1 ZBTB20 NR4A1 FLI1 ZNF793 STAT4 TBX21 ETS1 BCL11B IKZF3 NFIL3 E2F2 BRCA1 E2F8 E2F7 MYBL1
Δ mean AUCell
−0.02
0.00
0.02
FDR < 0.05 in the cluster (BH)
cluster vs all other cells
e
Validation: AMP-AD 2.0 microglia snRNA-seq (Luquez et al., 2025)
Cluster 0 top-100 score
0.8
0.4
Cluster 3 top-100 score
0.6
0.3
f
Validation: Visium spatial transcriptomics (Miyoshi et al., 2024)
Microglia C0
Microglia C3
Gray matter
White matter
Gray matter
White matter
AD vs Control 1.80*** -1.08 1.52* 1.79***
Female vs Male -1.42 -1.50 1.27 0.84
Braak 5–6 vs 0–2 0.95 -0.92 0.95 1.45
AD vs Control, females 1.74*** 1.28 -1.30 0.84
AD vs Control, males 0.91 -0.83 1.05 1.74*
Sex × AD 1.54* 1.12 -1.59* -1.54*
NES
2
1
0
−1
−2

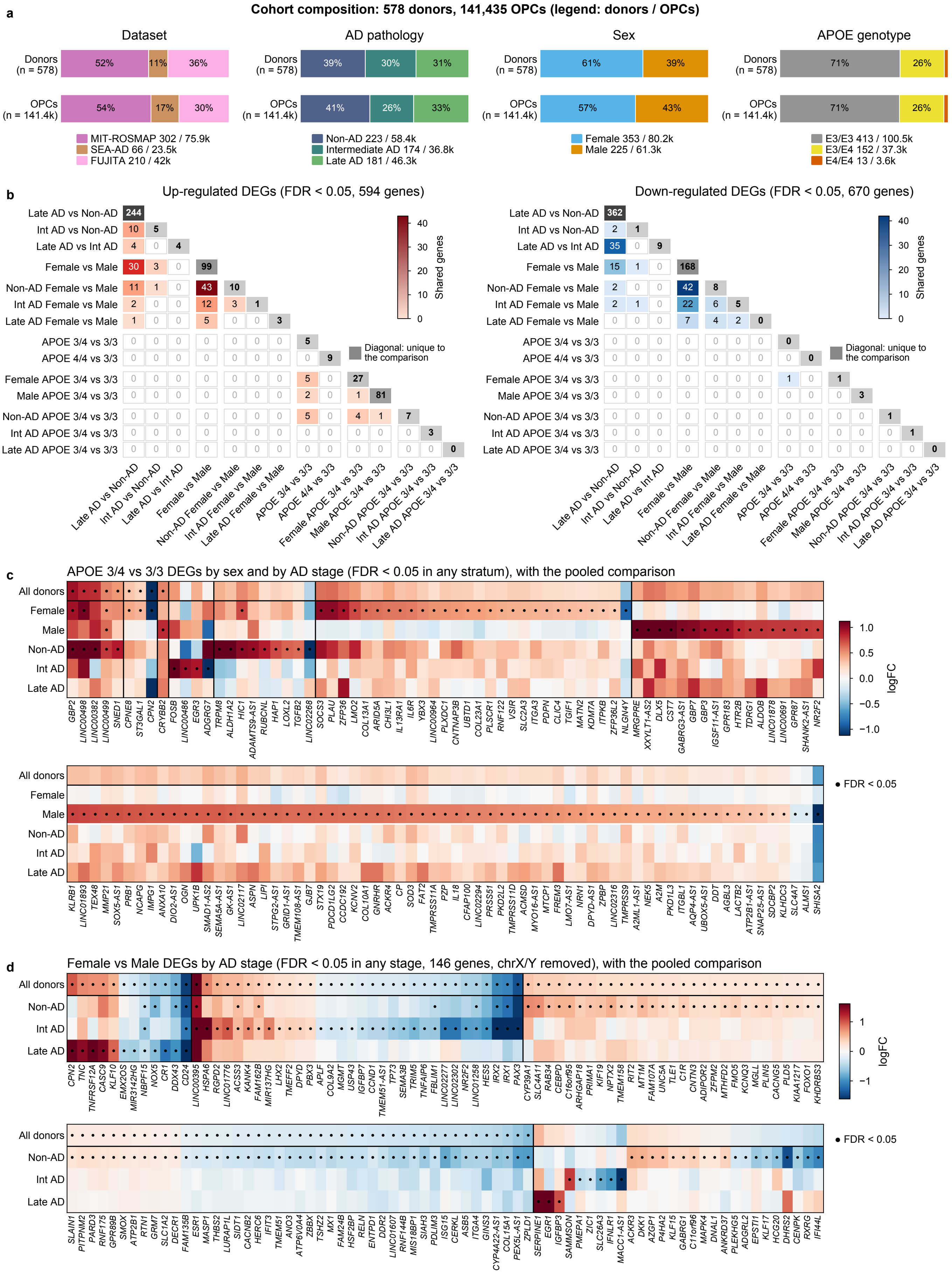

a
Cohort composition: 578 donors, 141,435 OPCs (legend: donors / OPCs)

Dataset
Donors (n = 578) 52% 11% 36%
OPCs (n = 141.4k) 54% 17% 30%
MIT-ROSMAP 302 / 75.9k
SEA-AD 66 / 23.5k
FUJITA 210 / 42k

AD pathology
Donors (n = 578) 39% 30% 31%
OPCs (n = 141.4k) 41% 26% 33%
Non-AD 223 / 58.4k
Intermediate AD 174 / 36.8k
Late AD 181 / 46.3k

Sex
Donors (n = 578) 61% 39%
OPCs (n = 141.4k) 57% 43%
Female 353 / 80.2k
Male 225 / 61.3k

APOE genotype
Donors (n = 578) 71% 26%
OPCs (n = 141.4k) 71% 26%
E3/E3 413 / 100.5k
E3/E4 152 / 37.3k
E4/E4 13 / 3.6k

b
Up-regulated DEGs (FDR < 0.05, 594 genes)
Late AD vs Non-AD 244
Int AD vs Non-AD 10 5
Late AD vs Int AD 4 0 4
Female vs Male 30 3 0 99
Non-AD Female vs Male 11 1 0 43 10
Int AD Female vs Male 2 0 0 12 3 1
Late AD Female vs Male 1 0 0 5 0 0 3
APOE 3/4 vs 3/3 0 0 0 0 0 0 0 5
APOE 4/4 vs 3/3 0 0 0 0 0 0 0 0 9
Female APOE 3/4 vs 3/3 0 0 0 0 0 0 0 5 0 27
Male APOE 3/4 vs 3/3 0 0 0 0 0 0 0 2 0 1 81
Non-AD APOE 3/4 vs 3/3 0 0 0 0 0 0 0 5 0 4 1 7
Int AD APOE 3/4 vs 3/3 0 0 0 0 0 0 0 0 0 0 0 0 3
Late AD APOE 3/4 vs 3/3 0 0 0 0 0 0 0 0 0 0 0 0 0 0
Late AD vs Non-AD
Int AD vs Non-AD
Late AD vs Int AD
Female vs Male
Non-AD Female vs Male
Int AD Female vs Male
Late AD Female vs Male
APOE 3/4 vs 3/3
APOE 4/4 vs 3/3
Female APOE 3/4 vs 3/3
Male APOE 3/4 vs 3/3
Non-AD APOE 3/4 vs 3/3
Int AD APOE 3/4 vs 3/3
Late AD APOE 3/4 vs 3/3
Shared genes
40 30 20 10 0
Diagonal: unique to the comparison

Down-regulated DEGs (FDR < 0.05, 670 genes)
Late AD vs Non-AD 362
Int AD vs Non-AD 2 1
Late AD vs Int AD 35 0 9
Female vs Male 15 1 0 168
Non-AD Female vs Male 2 0 0 42 8
Int AD Female vs Male 2 1 0 22 6 5
Late AD Female vs Male 0 0 0 7 4 2 0
APOE 3/4 vs 3/3 0 0 0 0 0 0 0 0
APOE 4/4 vs 3/3 0 0 0 0 0 0 0 0 0
Female APOE 3/4 vs 3/3 0 0 0 0 0 0 0 1 0 1
Male APOE 3/4 vs 3/3 0 0 0 0 0 0 0 0 0 0 3
Non-AD APOE 3/4 vs 3/3 0 0 0 0 0 0 0 0 0 0 0 1
Int AD APOE 3/4 vs 3/3 0 0 0 0 0 0 0 0 0 0 0 0 1
Late AD APOE 3/4 vs 3/3 0 0 0 0 0 0 0 0 0 0 0 0 0 0
Late AD vs Non-AD
Int AD vs Non-AD
Late AD vs Int AD
Female vs Male
Non-AD Female vs Male
Int AD Female vs Male
Late AD Female vs Male
APOE 3/4 vs 3/3
APOE 4/4 vs 3/3
Female APOE 3/4 vs 3/3
Male APOE 3/4 vs 3/3
Non-AD APOE 3/4 vs 3/3
Int AD APOE 3/4 vs 3/3
Late AD APOE 3/4 vs 3/3
Shared genes
40 30 20 10 0
Diagonal: unique to the comparison

c
APOE 3/4 vs 3/3 DEGs by sex and by AD stage (FDR < 0.05 in any stratum), with the pooled comparison
All donors
Female
Male
Non-AD
Int AD
Late AD
GBP2 LINC00498 LINC00382 LINC00499 SNED1 CPNE8 ST3GAL1 CPN2 CRYBB2 FOSB LINC00486 EGR3 ADGRG7 TRPM8 ALDH1A2 HIC1 ADAMTS9-AS1 RUBCNL HAP1 LOXL2 TGFB2 LINC02268 SOCS3 PLAU ZFP36 LMO2 COL13A1 ARID5A CHI3L1 IL13RA1 IL6R YBX3 LINC00964 PLXDC1 CNTNAP3B UBTD1 COL23A1 PLSCR1 RNF122 VSIR SLC2A3 ITGA3 PDPN CLIC4 TGIF1 MATN2 KDM7A ITPKB ZFP36L2 NLGN4Y MRGPRE XXYLT1-AS2 DLX5 CST7 GABRG3-AS1 GBP7 GBP3 IGSF11-AS1 GPR183 HTR2B TDRG1 ALDOB LINC01878 LINC00691 GPR87 SHANK2-AS1 NR2F2
logFC
1.0 0.5 0.0 −0.5 −1.0
All donors
Female
Male
Non-AD
Int AD
Late AD
KLRB1 LINC01893 TEX48 MMP21 SOX5-AS1 PRB1 NCAPG IMPG1 ANXA10 DIO2-AS1 OGN UPK1B SMAD1-AS2 SEMA5A-AS1 GK-AS1 LINC02117 ASPN LIPI STPG2-AS1 GRID1-AS1 TMEM108-AS1 GJB7 STX19 PDCD1LG2 CCDC192 KCNV2 COL10A1 GNRHR ACKR4 CP SOD3 FAT2 TMPRSS11A PZP IL18 CFAP100 LINC02294 PRSS51 PKD2L2 TMPRSS11D ACMSD MYO16-AS1 MTCP1 FREM3 LMO7-AS1 NRN1 DPYD-AS1 ZPBP LINC02316 TMPRSS9 A2ML1-AS1 NEK5 A2M PKD1L3 ITGBL1 AQP4-AS1 UBOX5-AS1 DDT AGBL3 LACTB2 ATP2B1-AS1 SNAP25-AS1 SDCBP2 KLHDC3 SLC4A7 ALMS1 SHISA2
● FDR < 0.05

d
Female vs Male DEGs by AD stage (FDR < 0.05 in any stage, 146 genes, chrX/Y removed), with the pooled comparison
All donors
Non-AD
Int AD
Late AD
CPN2 TNC TNFRSF12A CASC9 KLF10 EMX2OS MIR3142HG NBPF15 NOX5 CR1 DDX43 CD24 LINC00395 HSPA6 RGPD2 LINC01776 ACSS3 KANK4 FAM162B MIR137HG LHX2 TMEFF2 DPYD PBX3 APLF COL9A2 MGMT USP43 IGFBP7 CCND1 TMEM51-AS1 TP73 SEMA3B TRIM5 TNFAIP6 FBLIM1 LINC02277 LINC02302 NR2F2 LINC01258 HES5 IRX2 IRX1 PAX3 CYP39A1 SLC4A11 RAB34 CEBPD C16orf95 ARHGAP18 PRIMA1 KIF19 NPTX2 TMEM158 RIT2 MT1M FAM107A UNC5A TLE1 C1R CNTN3 ADIPOR2 ZFPM2 MTHFD2 FMO5 KCNQ3 MGLL PLIN5 CACNG5 PLD5 KIAA1217 FOXO1 KHDRBS3
logFC
1 0 −1
All donors
Non-AD
Int AD
Late AD
SLAIN1 PITPNM2 PARD3 RNF175 GPR89B SMOX ATP2B1 RTN1 GRM7 SLC1A2 DECR1 FAM135B ESR1 MASP1 THBS2 LURAP1L SIDT1 CACNB2 HERC6 IFIT3 TMEM51 ANO3 ATP6V0A4 ZBBX TSHZ2 MX1 FAM24B HSF2BP RELN ENTPD1 DDR2 LINC01607 RNF144B MIS18BP1 SIAH3 PDLIM3 ISG15 CERKL ASB5 ITGA4 GINS3 CYP4A22-AS1 COL15A1 PEX5L-AS1 ZPLD1 SERPINE1 EGR1 IGFBP3 SAMMSON PMEPA1 ZIC1 SLC26A3 IFNLR1 MACC1-AS1 ACKR3 DKK1 AZGP1 P4HA2 KLF15 GABRG1 C11orf96 MAPK4 DNAL1 ANKRD37 PLEKHG5 ADGRL2 EPSTI1 KLF17 HCG20 DHRS2 CENPK RXRG IFI44L
● FDR < 0.05

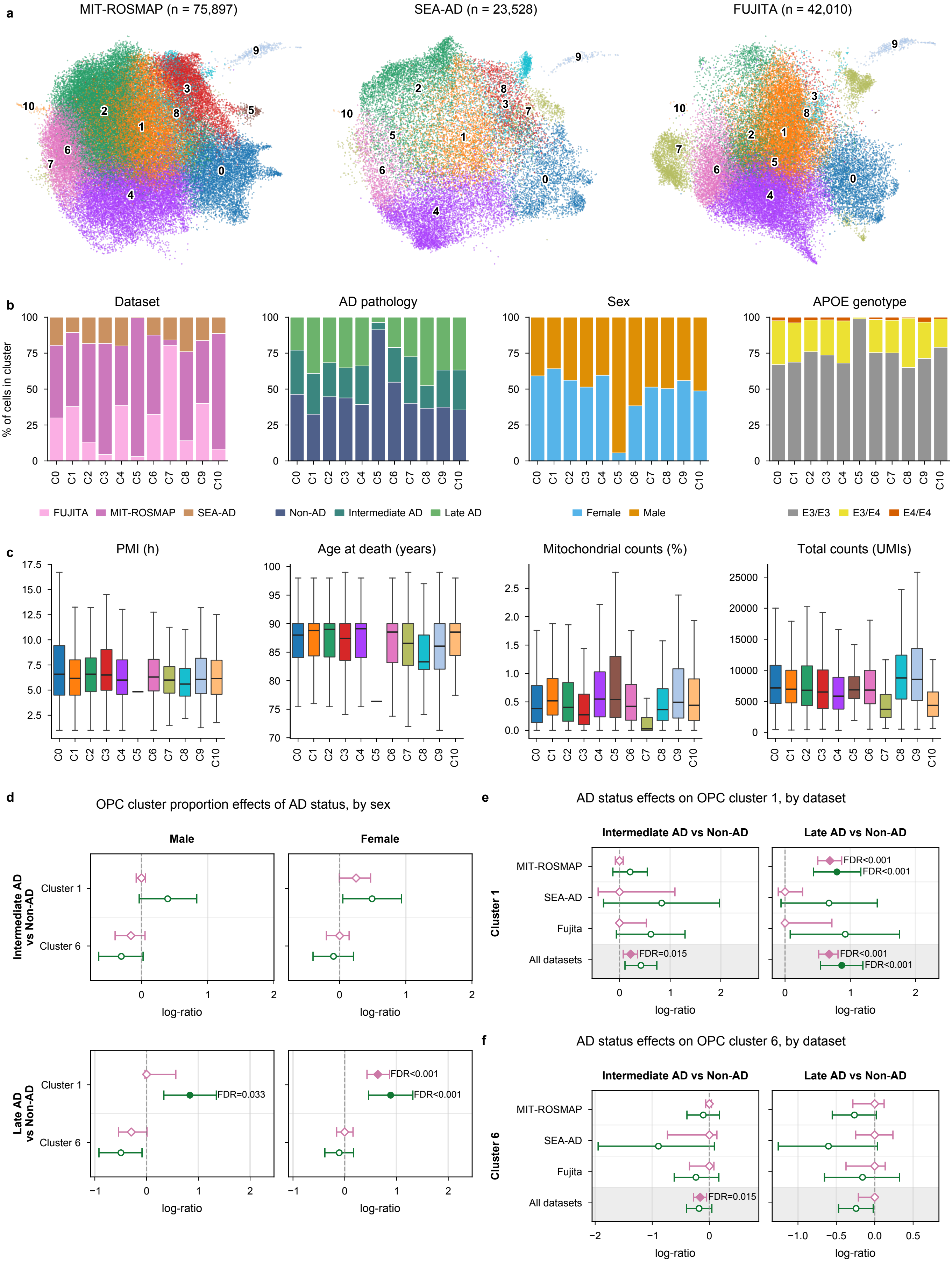

a
MIT-ROSMAP (n = 75,897)
0
1
2
3
4
5
6
7
8
9
10
SEA-AD (n = 23,528)
0
1
2
3
4
5
6
7
8
9
10
FUJITA (n = 42,010)
0
1
2
3
4
5
6
7
8
9
10
b
% of cells in cluster
Dataset
0 25 50 75 100
C0 C1 C2 C3 C4 C5 C6 C7 C8 C9 C10
FUJITA
MIT-ROSMAP
SEA-AD
AD pathology
0 25 50 75 100
C0 C1 C2 C3 C4 C5 C6 C7 C8 C9 C10
Non-AD
Intermediate AD
Late AD
Sex
0 25 50 75 100
C0 C1 C2 C3 C4 C5 C6 C7 C8 C9 C10
Female
Male
APOE genotype
0 25 50 75 100
C0 C1 C2 C3 C4 C5 C6 C7 C8 C9 C10
E3/E3
E3/E4
E4/E4
c
PMI (h)
2.5 5.0 7.5 10.0 12.5 15.0 17.5
C0 C1 C2 C3 C4 C5 C6 C7 C8 C9 C10
Age at death (years)
70 75 80 85 90 95 100
C0 C1 C2 C3 C4 C5 C6 C7 C8 C9 C10
Mitochondrial counts (%)
0.0 0.5 1.0 1.5 2.0 2.5
C0 C1 C2 C3 C4 C5 C6 C7 C8 C9 C10
Total counts (UMIs)
0 5000 10000 15000 20000 25000
C0 C1 C2 C3 C4 C5 C6 C7 C8 C9 C10
d
OPC cluster proportion effects of AD status, by sex
Male
Female
Intermediate AD vs Non-AD
Cluster 1
Cluster 6
0 1 2
log-ratio
0 1 2
log-ratio
Late AD vs Non-AD
Cluster 1
Cluster 6
FDR=0.033
−1 0 1 2
log-ratio
FDR<0.001
FDR<0.001
−1 0 1 2
log-ratio
e
AD status effects on OPC cluster 1, by dataset
Cluster 1
Intermediate AD vs Non-AD
Late AD vs Non-AD
MIT-ROSMAP
SEA-AD
Fujita
All datasets
FDR=0.015
0 1 2
log-ratio
FDR<0.001
FDR<0.001
FDR<0.001
FDR<0.001
0 1 2
log-ratio
f
AD status effects on OPC cluster 6, by dataset
Cluster 6
Intermediate AD vs Non-AD
Late AD vs Non-AD
MIT-ROSMAP
SEA-AD
Fujita
All datasets
FDR=0.015
−2 −1 0
log-ratio
−1.0 −0.5 0.0 0.5
log-ratio

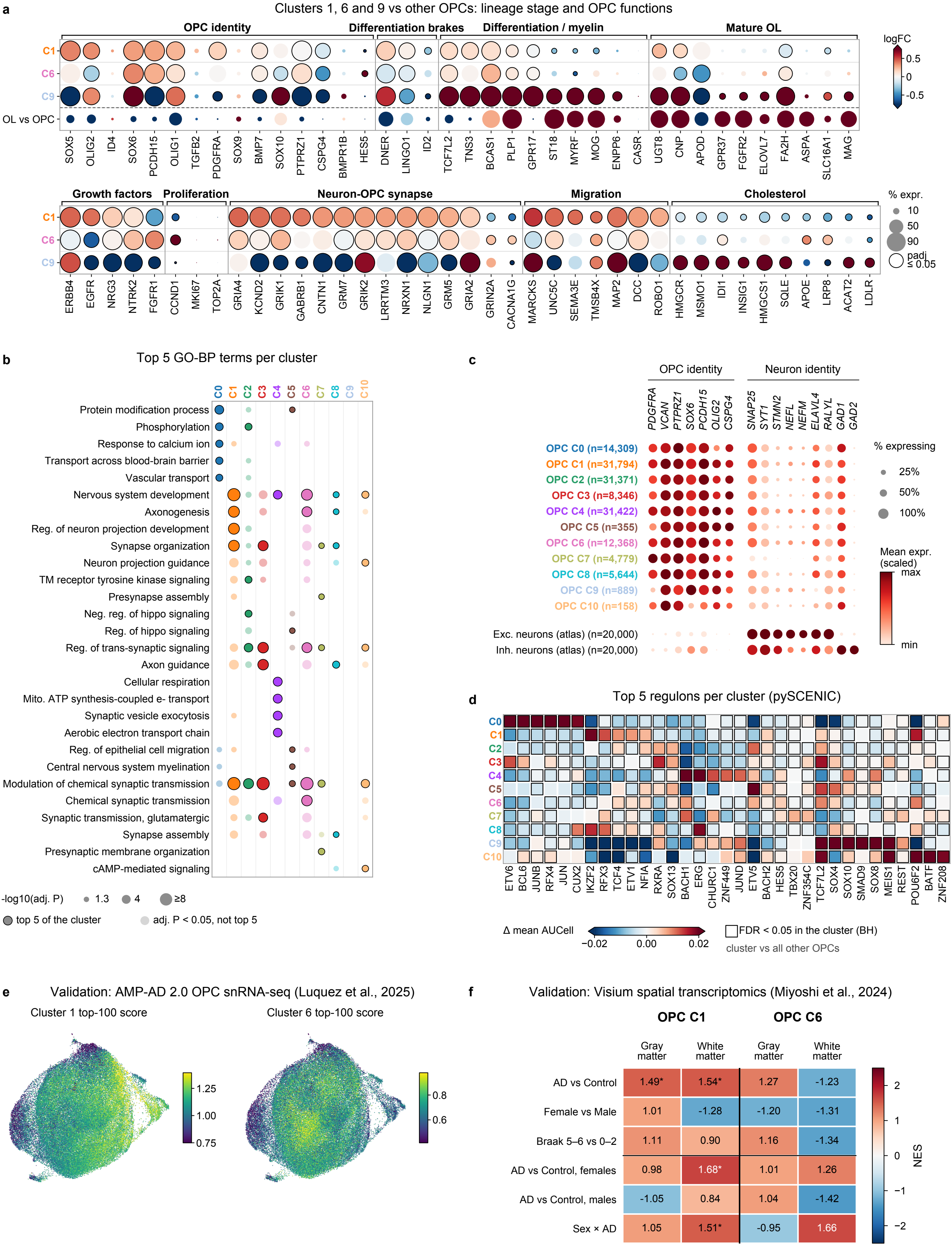

a
Clusters 1, 6 and 9 vs other OPCs: lineage stage and OPC functions
OPC identity
Differentiation brakes
Differentiation / myelin
Mature OL
C1
C6
C9
OL vs OPC
SOX5 OLIG2 ID4 SOX6 PCDH15 OLIG1 TGFB2 PDGFRA SOX9 BMP7 SOX10 PTPRZ1 CSPG4 BMPR1B HES5
DNER LINGO1 ID2
TCF7L2 TNS3 BCAS1 PLP1 GPR17 ST18 MYRF MOG ENPP6 CASR
UGT8 CNP APOD GPR37 FGFR2 ELOVL7 FA2H ASPA SLC16A1 MAG
logFC
0.5
0
-0.5
Growth factors
Proliferation
Neuron-OPC synapse
Migration
Cholesterol
C1
C6
C9
ERBB4 EGFR NRG3 NTRK2 FGFR1
CCND1 MKI67 TOP2A
GRIA4 KCND2 GRIK1 GABRB1 CNTN1 GRM7 GRIK2 LRRTM3 NRXN1 NLGN1 GRM5 GRIA2 GRIN2A CACNA1G
MARCKS UNC5C SEMA3E TMSB4X MAP2 DCC ROBO1
HMGCR MSMO1 IDI1 INSIG1 HMGCS1 SQLE APOE LRP8 ACAT2 LDLR
% expr.
10
50
90
padj ≤ 0.05
b
Top 5 GO-BP terms per cluster
C0 C1 C2 C3 C4 C5 C6 C7 C8 C9 C10
Protein modification process
Phosphorylation
Response to calcium ion
Transport across blood-brain barrier
Vascular transport
Nervous system development
Axonogenesis
Reg. of neuron projection development
Synapse organization
Neuron projection guidance
TM receptor tyrosine kinase signaling
Presynapse assembly
Neg. reg. of hippo signaling
Reg. of hippo signaling
Reg. of trans-synaptic signaling
Axon guidance
Cellular respiration
Mito. ATP synthesis-coupled e- transport
Synaptic vesicle exocytosis
Aerobic electron transport chain
Reg. of epithelial cell migration
Central nervous system myelination
Modulation of chemical synaptic transmission
Chemical synaptic transmission
Synaptic transmission, glutamatergic
Synapse assembly
Presynaptic membrane organization
cAMP-mediated signaling
-log10(adj. P)
1.3
4
≥8
top 5 of the cluster
adj. P < 0.05, not top 5
c
OPC identity
Neuron identity
PDGFRA VCAN PTPRZ1 SOX6 PCDH15 OLIG2 CSPG4
SNAP25 SYT1 STMN2 NEFL NEFM ELAVL4 RALYL GAD1 GAD2
OPC C0 (n=14,309)
OPC C1 (n=31,794)
OPC C2 (n=31,371)
OPC C3 (n=8,346)
OPC C4 (n=31,422)
OPC C5 (n=355)
OPC C6 (n=12,368)
OPC C7 (n=4,779)
OPC C8 (n=5,644)
OPC C9 (n=889)
OPC C10 (n=158)
Exc. neurons (atlas) (n=20,000)
Inh. neurons (atlas) (n=20,000)
% expressing
25%
50%
100%
Mean expr. (scaled)
max
min
d
Top 5 regulons per cluster (pySCENIC)
C0
C1
C2
C3
C4
C5
C6
C7
C8
C9
C10
ETV6 BCL6 JUNB RFX4 JUN CUX2 IKZF2 RFX3 TCF4 ETV1 NFIA RXRA SOX13 BACH1 ERG CHURC1 ZNF449 JUND ETV5 BACH2 HES5 TBX20 ZNF354C TCF7L2 SOX4 SOX10 SMAD9 SOX8 MEIS1 REST POU6F2 BATF ZNF208
Δ mean AUCell
−0.02
0.00
0.02
FDR < 0.05 in the cluster (BH)
cluster vs all other OPCs
e
Validation: AMP-AD 2.0 OPC snRNA-seq (Luquez et al., 2025)
Cluster 1 top-100 score
1.25
1.00
0.75
Cluster 6 top-100 score
0.8
0.6
f
Validation: Visium spatial transcriptomics (Miyoshi et al., 2024)
OPC C1
OPC C6
Gray matter | White matter | Gray matter | White matter
AD vs Control 1.49* 1.54* 1.27 -1.23
Female vs Male 1.01 -1.28 -1.20 -1.31
Braak 5–6 vs 0–2 1.11 0.90 1.16 -1.34
AD vs Control, females 0.98 1.68* 1.01 1.26
AD vs Control, males -1.05 0.84 1.04 -1.42
Sex × AD 1.05 1.51* -0.95 1.66
NES
2
1
0
−1
−2
